# An integrated cardiac transcriptome atlas defines core disease and ageing signatures of the human heart

**DOI:** 10.64898/2026.12.21.775682

**Authors:** Robin J. E. A. Schmitt, Rafael R. Oexner, Catherine K. Takemura-James, Anna Zoccarato, Konstantinos Theofilatos, Ajay M. Shah

## Abstract

Numerous single-cell and single-nucleus RNA-sequencing studies of the human heart have emerged in recent years. However, they were processed with different gene annotations, filters and cell labels, preventing donor-level comparisons across studies. Herein, we mined 18 publicly available human heart single-cell and single-nucleus RNA-sequencing studies published up to the beginning of 2024 to generate an integrated cell atlas. The resulting atlas, CARTA (Cardiac Transcriptome Atlas), comprises 2,310,777 uniformly annotated cells and nuclei from 182 donors in 11 consensus cell types across broadly different cardiac pathologies. To demonstrate the utility of this atlas, we revealed a core disease signature with mostly cell-type-specific changes consistent across heterogeneous disease settings. We also assessed “healthy” ageing signatures in cardiomyocytes from non-diseased donors and derived an ageing score that tracked age in held-out validation studies. Interestingly, we found that cardiomyocytes did not shift along this ageing axis in several disease settings, thus delineating the differences between healthy ageing and maladaptive remodelling. CARTA provides a rich, harmonised resource for analyses of cell-specific transcriptional mechanisms involved in human heart ageing and disease.

## Introduction

The human heart comprises many interacting cell types that together sustain contraction, electrical conduction and tissue homeostasis^1,2^. Moreover, the transcriptional states of these cells vary according to numerous factors^3,4^, including demographics^5^, anatomical niche^2,6^, physiological and disease stress^7^. In recent years, single-cell and single-nucleus RNA-sequencing (scRNA-seq and snRNA-seq) have provided unprecedented information on such changes in transcriptional states.

This information, however, largely comes from single studies, each with its own diagnostic definitions, gene annotation, quality filters and cell labels, with few atlas-level studies that are powered to separate the changes shared between cardiomyopathies from those specific to one disease. The same holds for age, the largest risk factor for cardiovascular pathologies^8^: age-associated expression changes have mostly been reported within single cohorts^5^ but whether there are robust changes that reproduce in validation cohorts remains to be established.

To date, bulk and single-nucleus studies of heart failure have been combined to define conserved multicellular programmes^9^. Additionally, a recent study combined multiple snRNA-seq datasets to allow larger-scale analyses^10^; however, its integration step was performed on a subset of genes.

In this work, we undertook a comprehensive, systematically harmonised analysis of the public scRNA-seq and snRNA-seq datasets with a benchmarked integration to define a consensus cardiac transcriptome, conserved disease signatures and cell-type-specific adaptations in health and disease across studies. Publicly available scRNA-seq and snRNA-seq studies of the human heart were accessed and re-processed from their count matrices in one pipeline: gene identifiers were reconciled release by release to Ensembl 110, quality control and doublet removal used uniform thresholds across studies, the scANVI^11^ (single-cell ANnotation Using Variational Inference) integration model was trained on all genes and selected by benchmarking a comprehensive grid of hyperparameters, and consensus cell types were assigned by an ensemble of scANVI and CellTypist^12^. The resulting Cardiac Transcriptome Atlas (CARTA) comprises 2,310,777 cells and nuclei from 182 donors in 18 studies. On donor-level profiles, we then investigated which genes change in ischaemic and non-ischaemic cardiomyopathy, which of these changes are shared, how predefined gene programmes of cardiomyocytes change in disease, and whether cardiomyocytes and fibroblasts carry an ageing signature that transfers to held-out validation studies and is altered by disease.

## Methods

### Construction of the integrated atlas

#### Integrated datasets and cohort definition

Studies were included if they (i) reported scRNA-seq or snRNA-seq data (ii) of adult human heart tissue, (iii) had been published in a peer-reviewed journal up to the beginning of 2024, and (iv) made raw or preprocessed count matrices publicly available in a form that could be reduced to a gene-by-cell count matrix with a recoverable gene identifier space. Fetal and embryonic hearts and in vitro models were outside the scope of this atlas. Nineteen studies met these criteria and were accessed and converted; 18 of them, with 182 donors, passed quality control and form the integrated atlas. They span healthy controls, ischaemic cardiomyopathy (ICM; infarcted and non-infarcted regions), non-ischaemic cardiomyopathy (NICM), hypertrophic cardiomyopathy (HCM) and aortic stenosis (AS) (Supplementary Table 1). Each study was accessed from its public repository, and converted to a uniform AnnData^13^ container. All datasets had been published before. Ethical approval and informed consent were obtained in the original studies, as reported in the respective publications; no new human samples were collected for this work.

#### Metadata harmonisation and consensus vocabularies

Donor- and sample-level metadata were collected from each publication, its supplementary tables and its repository submission. Metadata collected were donor identifier, sample identifier, age, sex, diagnosis, anatomical region, cell source (whole cells versus isolated nuclei) and, where reported, sequencing chemistry, body-mass index, left-ventricular ejection fraction (LVEF), hypertension, diabetes, tobacco use, heart weight, left-ventricular dimensions and derived indices. This information is attached to the cell axis of the integrated object, so that every cell carries its donor’s clinical record. Because the contributing studies use incompatible vocabularies for some concepts, consensus levels were defined for cell type, anatomical location, and disease state. All studies were then manually mapped to these consensus levels. The clinical variables that are available beyond those analysed here, and the studies that report them, are shown in Supplementary Figure 1.

#### Conversion and gene-identifier reconciliation

Public scRNA-seq and snRNA-seq datasets are distributed under heterogeneous gene-identifier conventions. In this cohort three styles co-exist: HUGO Gene Nomenclature Committee (HGNC)^14^ approved symbols, Ensembl^15^ stable gene IDs without a version suffix, and Ensembl IDs with a trailing .N version suffix. Studies were also generated against different Ensembl releases spanning roughly release 80 to release 110. We therefore implemented a release-aware harmonisation that terminates every study on the same reference release and the same identifier space.

To harmonise gene identifiers between studies, we first translated all data coded in HGNC symbols into the Ensembl gene identifier (ENSG) namespace. In case of studies not recording Ensembl release, we scanned releases 80 to 110 and selected the release against which the largest fraction of symbols matched exactly. Each symbol was then looked up in the best-fitting release and antisense and pseudogene biotypes were filtered out. As the translation from HGNC symbols to the ENSG namespace is not a strict one-to-one mapping, we (i) renamed exact 1:1 mappings in place, (ii) summed up counts if multiple HGNC symbols mapped to the same ENSG (n:1), (iii) evenly split and rounded counts in case of 1:n mappings.

Next, we identified pseudo-autosomal region duplicates and reconciled them by averaging their counts and rounding to integers, keeping one entry per locus. We also removed Ensembl gene ID version suffixes to further normalise our gene names.

After harmonising the initial gene namespace to ENSG, we performed a release walk by using the publicly available Ensembl mapping sessions and stable id event tables. Per mapping session, we applied per-gene events, thereby dropping retired IDs, renaming 1:1 events, summing up n:1 relationships, and splitting evenly in case of 1:n splits.

After all datasets had been converted to Ensembl release 110, we mapped back to HGNC symbols, performing the initial symbol-to-Ensembl mapping step in reverse, but with Ensembl release 110 as source. We then restricted the gene axis to the HGNC approved-symbol table, keeping only the locus groups protein-coding gene and non-coding RNA. The approved-symbol table was obtained from the HGNC custom download.

Finally, all studies were combined into one composite AnnData object, comprising 3,142,010 cells and nuclei and 26,817 genes.

#### Quality control and doublet removal

We then annotated the combined object with mitochondrial and ribosomal gene flags and computed per-cell quality-control metrics with scanpy^16^. Furthermore, we applied filters to ensure: (i) total counts of at least 200 per cell or nucleus, (ii) mitochondrial fraction below 20% for whole cells and below 5% for nuclei, (iii) ribosomal fraction below 20% for whole cells and below 5% for nuclei. The mitochondrial and ribosomal thresholds follow Kanemaru et al.^2^. Samples retaining fewer than 30 cells were dropped entirely.

Finally, we applied Scrublet^17^ doublet detection per study with sample as batch key and applied a global cut-off to retain cells with a doublet score lower than 0.3.

#### Study integration with scVI and scANVI

As integration model we chose scANVI^11^, which was shown to perform best in other atlas-level studies^18^. Integration was performed using the raw counts layer and sample as batch key. To retain as much information as possible, we performed no highly-variable-gene selection beforehand and no pre-normalisation. Integration was therefore performed on all 26,817 genes.

Our training protocol comprised two steps: (i) training single-cell variational inference (scVI)^19^ models for 200 epochs with early stopping (patience 40), batch size 4,096, (ii) initialising scANVI from the trained scVI model using the cell-type labels of Kanemaru et al.^2^ as reference and fine-tuning for up to 100 epochs with early stopping (patience 40), gradient clipping, batch size 4,096 and a learning-rate schedule. For downstream visualisation steps, a nearest-neighbour graph was computed on the scANVI latent space with correlation distance and embedded with uniform manifold approximation and projection^20^ (UMAP; min_dist = 0.4).

To objectively and comprehensively optimise integration outcome, we performed hyperparameter search with benchmarking. The parameter grid comprised the number of hidden units {128, 256}, layers {2, 3, 4} and latent dimensionality {30, 40, 50}. Dropout rate was kept at 0.1, zero-inflated negative binomial (ZINB) distribution was used as gene likelihood.

After models were trained for all 18 parameter combinations, we used the scib-metrics Benchmarker^18^ to evaluate the latent representation of the scANVI model in the studies with a complete original cell-type annotation, using sample as batch variable and consensus cell-type label as biological variable. After benchmarking, the model with 256 hidden units, 2 layers and 40 latent dimensions was chosen.

#### Cell-type annotation

While an initial consensus cell type was extracted from the provided data per study, we performed an additional ensemble cell-type annotation to improve upon the provided cell-type assignment.

To this end, we utilised the scANVI generated class probabilities of the final selected scANVI model together with a CellTypist generated cell-type label that was obtained using the Healthy_Adult_Heart model^2,12^. The CellTypist cell-type assignment was performed with majority voting over the over-clustered neighbourhood graph. Its fine labels were retained in the metadata and mapped onto our 11 consensus categories through a curated dictionary. Finally, we applied an ensemble rule, utilising the CellTypist annotation for the bottom 15 % top-probability from scANVI. This ensures that the cases for which the scANVI model was least confident are reviewed with a secondary input. Labels provided by the original studies were mapped onto the same 11 consensus categories and used only to assess agreement and for benchmarking; apart from the reference labels of Kanemaru et al.^2^ on which scANVI was trained, they did not enter the ensemble.

### Disease-state differential expression and core disease signature

#### Pseudobulk differential expression by disease state

It has been shown that cell-level analyses tend to produce false discoveries when compared with donor-level analyses, and that cross-batch analyses should be conducted with batch as a covariate^21,22^. In accordance with that, differential expression was tested on donor-level pseudobulk of raw counts, with study as a covariate. Disease-versus-healthy differential expression was tested for every consensus cell type and diagnosis on donor-level pseudobulk: raw unique molecular identifier (UMI) counts were summed per donor and cell type over single-nucleus data from ventricular samples, and the three donors of Kuppe et al.^6^ sampled in both infarcted and non-infarcted regions contribute one profile per region. Donors with at least 10 nuclei of the cell type and recorded sex were retained. Genes were filtered, requiring a non-zero count in at least half of the donors of every study with at least three donors and a mean count of at least 10.

For each cell type, all diagnoses were compared with healthy donors in one negative binomial generalised linear model fitted with PyDESeq2^23^, with study, sex and diagnosis as covariates. The two profiles of each donor sampled in both regions were treated as independent. Each disease coefficient was tested with a Wald test, p values were adjusted with the Benjamini–Hochberg procedure^24^ to control the false discovery rate (adjusted p values are denoted q throughout), and genes were considered differentially expressed at q below 0.05 and an absolute log2 fold change above 0.5.

#### The core disease signature

For each cell type, the core disease signature comprised the genes identified in all three pathological diagnoses with healthy controls in the same study (NICM, ICM in non-infarcted regions and ICM in infarcted regions) where the direction of change in expression matched. HCM and AS did not contribute, because the HCM estimate is indirect and the AS contrast cannot be separated from study effects.

### Cardiomyocyte sub-atlas and gene programmes

#### Cardiomyocyte sub-atlas creation

For downstream analyses of cardiomyocytes, we first subset on the ensemble cell type cardiomyocyte and cells that had their cell type assigned by scANVI. We then computed a cardiomyocyte-specific neighbour graph directly on the scANVI latent space using k = 30 neighbours. The UMAP was recomputed from that graph with min_dist = 0.3, and Leiden clustering^25^ was run at resolution 0.5.

We then obtained cluster markers using a Wilcoxon rank-sum test on the normalised expression values. Clusters whose markers identified them as low-quality or as non-cardiomyocyte contaminants were removed. The remaining cells were then re-embedded and re-plotted and stored as a cardiomyocyte sub-atlas for downstream analyses.

Of the 555,348 cardiomyocytes labelled by scANVI, the removed clusters held 2,623 cells, 2,312 of them whole cells, leaving a sub-atlas of 552,725 cardiomyocytes (552,700 nuclei) from 157 donors and 14 studies. The cardiomyocyte per-nucleus analyses reported below used 463,626 nuclei from ventricular samples (apex, septum and ventricle) of 149 donors that had at least 300 detected genes, at least 500 counts, at most 5% mitochondrial counts, a provided doublet score of at most 0.25 where one was available, and an scANVI cardiomyocyte probability of at least 0.8.

#### Gene programme expression in cardiomyocytes

The states of cardiomyocytes were described by gene programmes and gene sets of earlier studies. Ten pathways were taken from the Hallmark collection of the Molecular Signatures Database (MSigDB)^26^: oxidative phosphorylation, fatty-acid metabolism, glycolysis, hypoxia, TGF-β signalling, TNF/NF-κB signalling, interferon-γ response, p53 pathway, unfolded protein response and apoptosis. Two further programmes were taken from the cardiac literature. The cardiomyocyte-stress programme (*NPPA*, *NPPB*, *MYH7*, *ACTA1*, *ANKRD1*, *XIRP2*, *LMCD1*, *PFKP*, *DES*, *UCHL1* and *FOXP1*) combines the natriuretic-peptide and β-myosin heavy chain genes elevated in the failing ventricle, the markers of stressed ventricular cardiomyocytes and the conserved markers of border-zone cardiomyocytes^2,5,6,27,28^. The adult contractile and calcium-handling programme (*ATP2A2*, *PLN*, *RYR2*, *MYH6* and *CKM*) comprises genes whose transcripts fall in failing human ventricle^5,27,29–32^.

We performed nucleus-level and donor-level analyses. Nuclei were scored on the two literature programmes using standard scanpy^16^ functions on log-transformed counts per 10,000: the mean expression of the programme genes minus the mean expression of control genes matched for expression level (25 expression bins, 50 control genes per programme gene). A nucleus was called stress-high when its score on the cardiomyocyte-stress programme lay above the 90th percentile of the healthy nuclei of its own study. We also calculated the per-donor share of stress-high nuclei for every donor with at least 200 cardiomyocyte nuclei.

The donor-level programme scores were computed from donor pseudobulk profiles: log2 counts per million, each gene z-scored against the healthy donors of the donor’s own study, and the score expressed in standard deviations of healthy donors (healthy SD). Genes detected in fewer than half of the profiles were not used. The score was the mean z of the programme genes. Donors of each diagnosis were compared with healthy donors by linear regression of the score on disease status adjusted for age and study. The p values were adjusted with the Benjamini–Hochberg procedure across the 12 programmes and the three diagnoses. A programme was considered significantly changed at q < 0.05. The share of stress-high nuclei was analysed with the same model; as it concerns a single programme, its p values are unadjusted.

### Donor-level ageing signature

#### Pseudobulk construction

The age analyses were run separately for cardiomyocytes and fibroblasts, the two most abundant consensus cell types. For both cell types, donor-level pseudobulk profiles were constructed by summing raw UMI counts for all genes across all nuclei of that cell type from a donor. Only single-nucleus data from ventricular samples (apex, septum and ventricle) were used. Donors sampled in more than one anatomical region were pooled into a single profile, whereas donors sampled in both an infarcted and a non-infarcted region contributed one profile per region.

Donors were retained if they contributed at least 50 nuclei of the analysed cell type and had both age and sex recorded; studies with fewer than three retained donors were removed. A gene was tested if it had a non-zero count in at least half of the donors of every retained study and a mean count of at least 10 across donors to ensure that a shared gene library across studies exists. This left 147 donors and 11,397 genes for cardiomyocytes, and 138 donors and 10,356 genes for fibroblasts. Three donors of Kuppe et al.^6^ contributed both an infarcted and a non-infarcted sample, thus being analysed as two distinct datapoints. In total, we analysed 150 cardiomyocyte and 141 fibroblast profiles.

#### Age-associated genes in healthy donors

To identify genes that are associated with ageing, we first filtered for healthy donors so that disease-related changes in gene expression would not influence this score (72 donors from nine studies for cardiomyocytes, 68 donors from eight studies for fibroblasts). For each gene, a negative binomial generalised linear model was fitted with PyDESeq2 with study, sex and age as covariates while age was the continuous variable. Dispersions were estimated and shrunk with the PyDESeq2 defaults, the age coefficient was tested with a Wald test, and p-values were adjusted with the Benjamini–Hochberg procedure as implemented in PyDESeq2. The ageing signature comprised all genes with q < 0.05, split by the sign of the age coefficient into an up set and a down set.

#### Donor ageing score

Utilising the age-associated genes, per-donor counts were converted to log2 counts per million. The expression of each gene was then transformed to a z value: its expression in a donor minus its mean in the healthy donors of the same study, divided by the standard deviation of healthy individuals. The healthy standard deviation measures how much healthy donors of the same study differ from one another. As some studies have only three healthy donors, it was not estimated separately for each study. Instead, one value per gene was obtained by averaging the variance within studies over all reference studies (pooled within-study standard deviation). A z value of 1 thus means that the gene expression lies one healthy standard deviation above the healthy mean of the donor’s study.

Studies with at least three healthy donors served as reference studies. All HCM and AS donors as well as the NICM donors of Chaffin et al.^33^ come from studies without healthy donors and were centred on the mean of all healthy reference donors. Genes with zero reference variance were assigned z = 0.

The z values of the signature genes were then combined into one score per donor: the mean z of the genes that increase with age minus the mean z of the genes that decrease with age. This raw score was divided by its pooled within-study standard deviation among healthy reference donors, so that scores are expressed in healthy-donor standard deviations (healthy SD).

#### Out-of-fold evaluation

To avoid scoring donors with genes that their own study helped to select, the gene selection and the scoring described above were repeated in a leave-one-study-out cross-validation. Each study with healthy donors was held out in turn, the signature was selected from the healthy donors of the remaining studies, and all donors of the held-out study were scored with it (out-of-fold scores). Donors of studies without healthy donors were scored with the signature from all studies. All analyses below use the out-of-fold scores; scores from the signature of all studies (in-sample) are reported for comparison only.

#### Validation of the ageing score in healthy donors

Agreement between score and chronological age in healthy donors was assessed in three ways. First, by the Spearman correlation within each study with at least five healthy donors, to test whether the score tracks age within a single study. Second, by the Spearman correlation across the healthy donors of all studies, which gives one overall estimate and includes studies too small to be tested alone. Third, by a linear regression of the score on age and study, to quantify the size of the association: its age coefficient multiplied by 10 gives the change in score per decade within studies.

#### Comparison of disease groups with healthy donors

We next tested whether diseased hearts score older or younger than healthy hearts. This comparison must account for two confounding factors: the score rises with age and age differs between diagnostic groups, and diseased donors should be compared with healthy donors of their own study as study effects cannot be accounted for otherwise. For each diagnosis with at least three donors, the out-of-fold score was therefore regressed on disease status, chronological age and study by linear regression. The disease coefficient δ is the difference from healthy donors of the same age and study, in healthy SD, and is reported with its 95% confidence interval (CI). A positive δ denotes older-looking expression.

To separate the effect of the infarct itself from that of ischaemic disease in general, infarcted and non-infarcted regions of ICM hearts were also compared directly. One model was fitted on the donors of studies with their own healthy donors, with the score regressed on group (healthy, non-infarcted or infarcted), age and study. The difference between the infarcted and the non-infarcted coefficient (Δ) was tested with a Wald test and is reported with its 95% CI. Because three donors contribute a profile to each region, standard errors in this model were clustered by donor.

To represent individual donors of different ages and studies on one ageing axis, an age-adjusted score was computed: each donor’s score minus the value predicted for a healthy donor of the same age and study, from a regression of the score on age and study in healthy reference donors.

The differential expression and age analyses used Python 3.14.4, PyDESeq2 0.5.4, statsmodels 0.14.6, SciPy 1.17.1, pandas 2.3.3 and NumPy 2.4.4. Code for the analyses and figures was generated and reviewed with the assistance of the generative AI model Claude (Anthropic, Fable 5.2). All code and its outputs were reviewed by the authors.

## Results

### Integrated single-cell and single-nucleus atlas of the human heart

#### Gene harmonisation, quality control and doublet removal

The 19 studies that met the inclusion criteria were brought onto a common gene axis by the release-aware reconciliation described in the Methods (Figure 1). After reconciliation, individual studies contributed between 14,543 and 24,761 genes, and their union of 26,817 genes forms the gene set of the atlas; all of them were kept for integration. The combined object held 3,142,010 cells and nuclei.

**Figure 1:**
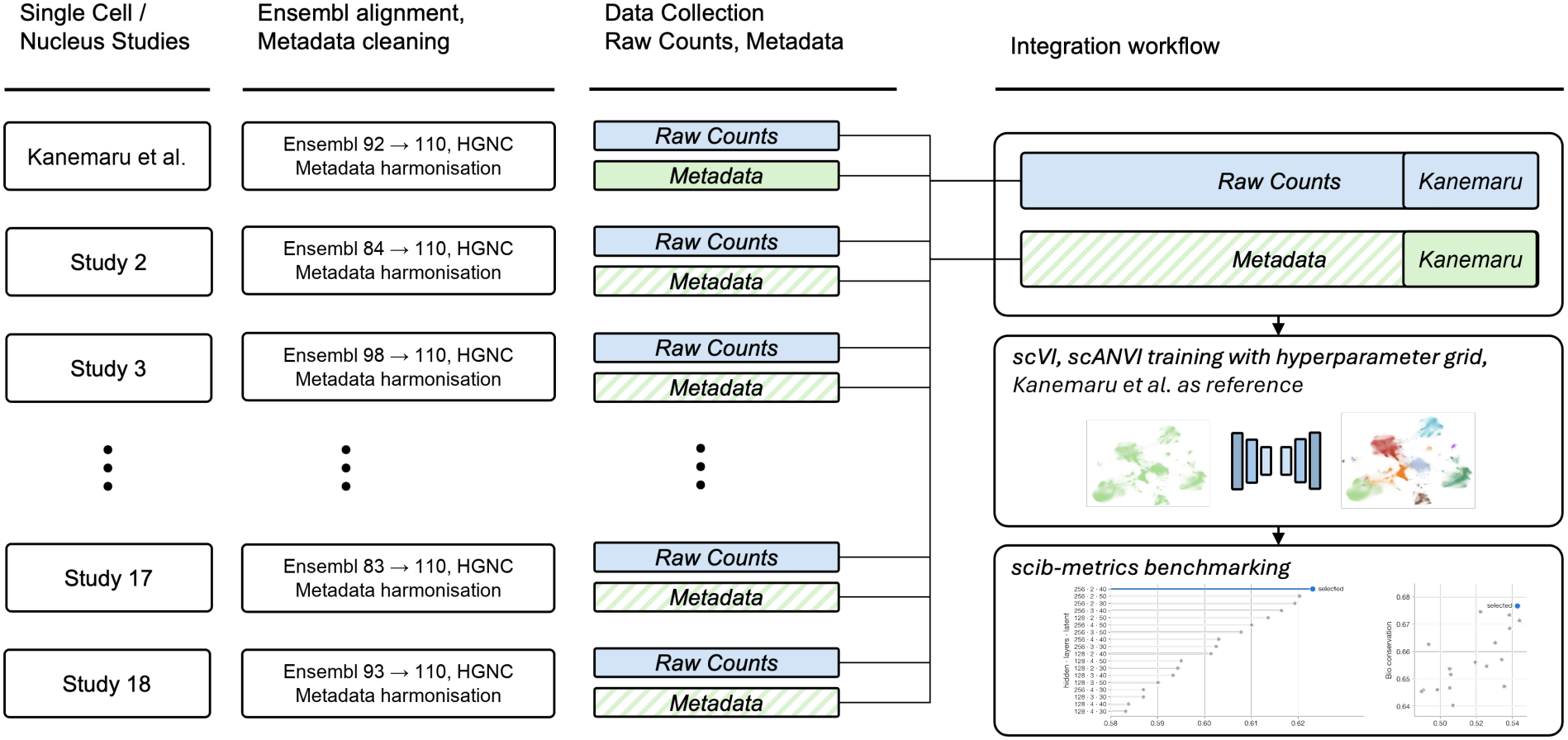
Overview of CARTA construction. Single-cell and single-nucleus studies were collected; the gene identifiers of each study were reconciled from the Ensembl release it was generated with to release 110 and mapped to HGNC symbols, and donor metadata were harmonised. Raw counts and metadata were combined, with the cell-type labels of Kanemaru et al.^2^ as reference, and scVI and scANVI models were trained over a hyperparameter grid and benchmarked with scib-metrics.

After quality control, 2,335,030 of these (74.3%) were retained while no data from Wehrens et al.^34^ (only 6,144 cells) passed quality control. Scrublet then removed 24,253 cells and nuclei with a doublet score of 0.3 or higher (1.0% overall; 0 to 3.3% per study), leaving the final 2,310,777 cells and nuclei of the integrated atlas (Supplementary Table 2).

#### CARTA, the integrated atlas

CARTA holds 93 healthy donors, 35 donors with non-ischaemic cardiomyopathy (NICM), 21 donors with ischaemic cardiomyopathy (ICM) sampled in non-infarcted regions, 20 donors with hypertrophic cardiomyopathy (HCM), 14 donors with ICM sampled in infarcted regions and 5 donors with aortic stenosis (AS). All disease categories except AS are represented in more than one study. The total number of donors sums to 188 as six donors, three from Kuppe et al.^6^ and three from Rao et al.^35^, contribute both an infarcted and a non-infarcted sample (Figure 2b). The studies contributing the most donors are Koenig et al.^5^ (45 donors), Chaffin et al.^33^ (26 donors), Kuppe et al.^6^ (23 donors), Kanemaru et al.^2^ (22 donors) and Simonson et al.^36^ (15 donors). Beyond age, sex, diagnosis, anatomical location and cell source, which are recorded for all donors, the harmonised metadata hold further clinical variables for subsets of donors, among them LVEF (110 donors from eight studies), body-mass index (109 donors from seven studies), hypertension (78 donors from seven studies) and diabetes (75 donors from five studies; Supplementary Figure 1). These metadata are available in CARTA for downstream analyses.

**Figure 2:**
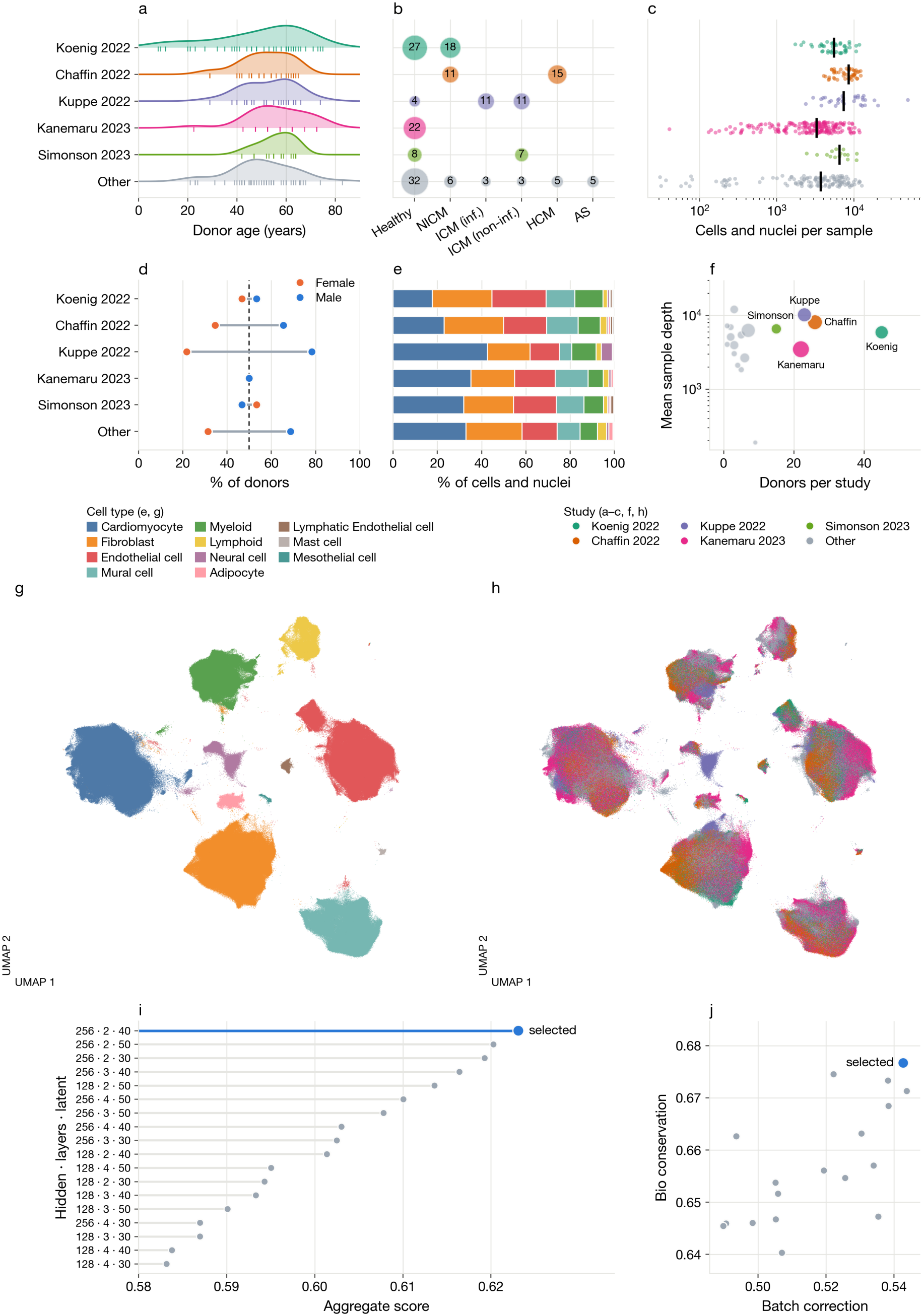
CARTA, the integrated atlas of the human heart. Panels a–e show one row per study for the five studies with most donors, and the remaining 13 studies are pooled as “Other”; panels a, b, c, f and h are coloured by study. (a) Donor age distribution per study (kernel density, one tick per donor). (b) Donors per study and consensus diagnosis; bubble area and label denote donor count. The six donors sampled in both an infarcted and a non-infarcted region appear in both ICM columns. (c) Sample depth: cells and nuclei per sample (log scale, one point per sample, black bar at the median). (d) Sex balance: percentage of female and male donors per study; dashed line at 50%. (e) Consensus cell-type composition per study, as a percentage of cells and nuclei. (f) Scale and depth of all 18 studies: donors per study against mean cells and nuclei per sample (log scale); marker size increases with total cells and nuclei. (g, h) Uniform manifold approximation and projection (UMAP) of the scANVI latent space for the 1,963,963 cells and nuclei whose consensus cell-type label was assigned by scANVI, coloured by consensus cell type (g) and by study (h; five studies with the most donors, other studies in grey); points are drawn in random order. (i, j) Integration benchmarking across the hyperparameter grid: scib-metrics scores on the scANVI latent space for all 18 investigated configurations (ZINB likelihood, dropout 0.10); the selected model (256 hidden units, 2 layers, 40 latent dimensions) is shown in blue. (i) Aggregate score per configuration, labelled hidden units · layers · latent dimensions and ordered by score. (j) Bio-conservation against batch-correction score for each configuration.

The anatomical locations from which the samples were taken are ventricle-dominated (1,257,653 cells and nuclei derive from the ventricles, 480,321 from the apex, 153,671 from the septum). Another 305,906 cells and nuclei derive from the atria and 113,226 (all single-nucleus) from the conduction system.

Consensus annotation resolves 11 cell types across the atlas: cardiomyocytes (726,731 cells and nuclei), fibroblasts (535,653), endothelial cells (415,973), mural cells (278,864), myeloid (208,251) and lymphoid (66,167) immune cells, neural cells (34,369), adipocytes (22,639), lymphatic endothelial cells (12,080), mast cells (6,595) and mesothelial cells (3,455). In the joint latent space, cells group by cell type (Figure 2g) while studies mix (Figure 2h). Metadata were harmonised to three consensus levels (cell type, anatomical location, disease state) so that donor covariates are comparable across studies.

#### Hyperparameter search and benchmarking select the integration model

To objectively optimise the integration performance, we searched a hyperparameter grid for parameters of the scANVI model. Per hyperparameter configuration, we performed scVI and scANVI model training and benchmarked the resulting model.

The selected model comprised 256 hidden units over 2 layers with 40 latent dimensions, ZINB likelihood with per-gene dispersion and a dropout of 0.1. This model achieved the highest recorded aggregate score of 0.6231, composed of the best bio-conservation score in the grid of 0.6767 and a batch-correction score of 0.5427 (Figure 2i, j; Supplementary Table 3). Wider networks (256 hidden units) scored higher than narrower ones in every configuration, and two layers outperformed three or four at every width and latent size, whereas latent dimensionality had a smaller effect: 30 dimensions always scored lowest, while 40 and 50 alternated. The spread in the aggregate score reached from 0.5832 to 0.6231.

#### Ensemble cell-type annotation

Cell-type labels came from an ensemble of the integrated scANVI model and CellTypist. scANVI supplied the label for 1,963,963 cells and nuclei (85.0%) and CellTypist for the 346,814 (15.0%) on which scANVI was least confident. The two classifiers agreed on 92.5% of all cells. Where the original study provided a label that maps onto the consensus categories (76.5% of cells), the ensemble agreed with it for 97.7%; the remaining 542,097 cells and nuclei (23.5%) carried no usable author label and were annotated by the ensemble alone.

### Disease-state differential expression

#### Per-disease analysis for all cell types

Disease-versus-healthy differential expression was tested on donor pseudobulk in one model per cell type, with study, sex and diagnosis as covariates. In cardiomyocytes, the model comprised 74 healthy donors from ten studies, 24 NICM donors, 18 ICM profiles from non-infarcted and 11 from infarcted regions and 20 HCM donors; healthy controls from the same study exist for NICM (Koenig et al.^5^), ICM in non-infarcted regions (Kuppe et al.^6^ and Simonson et al.^36^) and ICM in infarcted regions (Kuppe et al.^6^; Figure 3a). In cardiomyocytes, 1,795 genes changed in NICM, 307 in ICM (non-infarcted regions) and 3,472 in ICM (infarcted regions). Fibroblasts (669, 229 and 1,342 genes, in the same order), mural cells (862, 264 and 1,751), endothelial cells (497, 107 and 1,297) and myeloid cells (481, 162 and 1,382) showed the same pattern, with infarcted regions producing the most changes and non-infarcted regions the fewest. Lymphoid, neural, mast, adipocyte, lymphatic endothelial and mesothelial cells, represented by fewer nuclei per donor, exhibited fewer changed genes. HCM, estimated indirectly through the NICM donors of Chaffin et al.^33^, changed between 15 and 1,760 genes per cell type. AS cannot be separated from its study; compared with healthy donors of other studies it changed between 2,766 and 6,754 genes per cell type, but these counts may include study differences.

**Figure 3:**
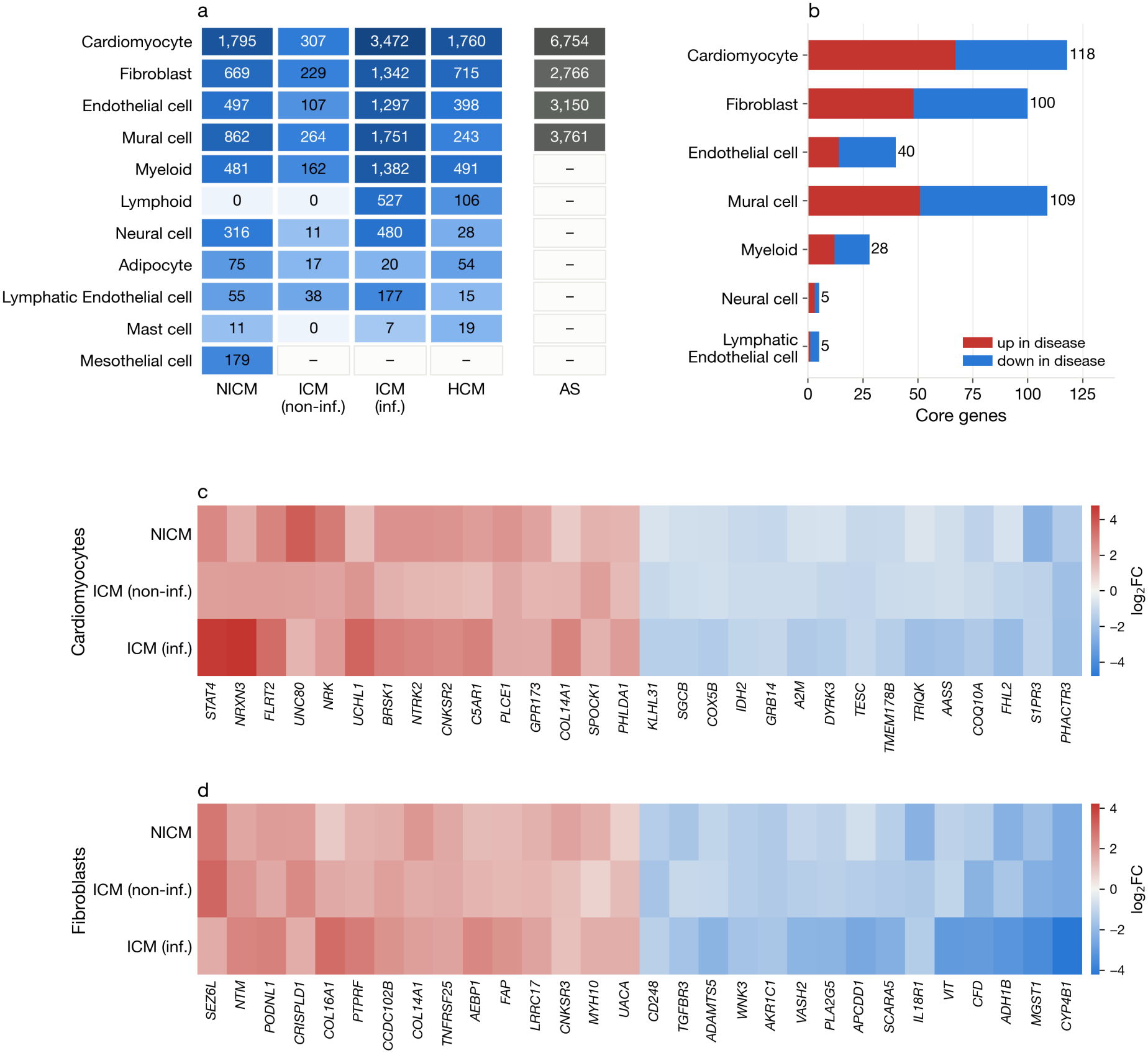
Disease-state differential expression on donor pseudobulk. (a) Genes changed in each cell type and diagnosis (q < 0.05, absolute log2 fold change > 0.5; one PyDESeq2 model per cell type with study, sex and diagnosis as covariates; each diagnosis against healthy donors). Each tile gives the number of changed genes; the darker shade denotes more genes. HCM has no healthy donors in its studies and was estimated indirectly through the NICM donors of Chaffin et al.^33^. AS (grey) comes from a single study without another diagnosis and was compared with all healthy donors adjusted for sex only. Empty cells: too few donors for the test. (b) Size of the core disease signature per cell type: genes changed in the same direction in NICM, ICM (non-infarcted regions) and ICM (infarcted regions). (c, d) log2 fold change in the three diagnoses of the 15 most increased and the 15 most decreased core genes of cardiomyocytes (c) and fibroblasts (d), ranked by their mean log2 fold change over the three diagnoses; all core genes are listed in Supplementary Table 4.

#### A core disease signature per cell type

Genes that changed in the same direction in all three diagnoses formed a core disease signature in seven cell types (Figure 3b; Supplementary Table 4): 118 genes in cardiomyocytes, 109 in mural cells, 100 in fibroblasts, 40 in endothelial cells, 28 in myeloid cells and 5 each in neural and lymphatic endothelial cells, whereas lymphoid cells, mast cells and adipocytes shared none; mesothelial cells had too few donors to be tested in all three diagnoses. The cardiomyocyte core comprised 67 genes up in disease, among them *STAT4*, *NRXN3*, *FLRT2*, *UCHL1*, *C5AR1* and *BCL2*, and 51 down, among them *FHL2*, *SGCB*, *CKM* and genes of mitochondrial metabolism such as *COX5A*, *COX5B*, *MDH2* and *IDH2* (Figure 3c; Supplementary Table 4). The fibroblast core included genes associated with fibroblast activation and the extracellular matrix, with *PODNL1*, *NTM*, *COL16A1*, *AEBP1* and *FAP* among the 48 genes up and *APCDD1* and *SCARA5* among the 52 genes down (Figure 3d). In both cell types, the largest fold changes were seen in infarcted regions.

### Cardiomyocyte gene programmes in disease

Unsupervised clusters of cardiomyocyte nuclei can reflect RNA content and tissue handling as much as cell state, so we described cardiomyocytes by gene programmes informed by published marker genes and gene sets (Methods; Supplementary Table 5). The 463,626 ventricular cardiomyocyte nuclei of the sub-atlas were scored on the two literature programmes (Supplementary Figure 2a, b), and each programme was tested per donor against healthy donors of the same study (Supplementary Figure 2c; Supplementary Table 6).

The adult contractile and calcium-handling programme was lower in NICM (δ = −2.52 healthy SD, 95% CI −3.14 to −1.91; Koenig et al.^5^, 13 vs 25 donors) and in non-infarcted regions of ICM hearts (δ = −1.85, 95% CI −2.74 to −0.96; Kuppe et al.^6^ and Simonson et al.^36^, 18 vs 12; Supplementary Figure 2c, e). In infarcted regions the difference did not reach significance (δ = −1.66, q = 0.11). In NICM, oxidative phosphorylation (−1.49), fatty-acid metabolism (−1.53), the unfolded protein response (−1.27), the p53 pathway (−1.11), glycolysis (−1.08) and apoptosis (−0.98) were also lower (all q < 0.05). In non-infarcted regions of ICM hearts, no other programme changed.

In infarcted regions, TGF-β signalling was higher than in healthy donors (δ = +2.10, 95% CI 0.49 to 3.72, q = 0.046), and the cardiomyocyte-stress programme was elevated without reaching significance (δ = +1.74, 95% CI 0.31 to 3.16, q = 0.055).

At the level of nuclei, stress-high nuclei made up a mean of 11% of the cardiomyocyte nuclei of healthy donors, 28% in non-infarcted regions of ICM hearts and 46% in infarcted regions. Relative to healthy donors of the same study, their share was 36 percentage points higher in infarcted regions (95% CI 15 to 57, p = 0.001; 8 vs 4 profiles; Supplementary Figure 2d). The difference for non-infarcted regions (+14 points, 95% CI −0.4 to 29, p = 0.057; 16 vs 12 profiles) did not reach significance.

### An ageing signature in cardiomyocytes and fibroblasts

#### Age-associated genes in healthy donors

To test whether ageing leaves a reproducible transcriptional trace, we modelled donor age in healthy donors separately for cardiomyocytes and fibroblasts. In cardiomyocytes, 111 of 11,397 tested genes changed significantly with age, 87 increasing and 24 decreasing (Figure 4a; Supplementary Table 7). The most significant change was found for *COL25A1* (+0.79 log2 fold change per decade), followed by *KCTD8*, *KLHL6*, *GRIK5*, *PRUNE2, LITAF* and *PDLIM3*. In fibroblasts, only 10 of 10,356 genes passed this threshold, 8 increasing and 2 decreasing (Figure 4b), led by *XG*, *LRRIQ1* and *RANBP17*.

**Figure 4:**
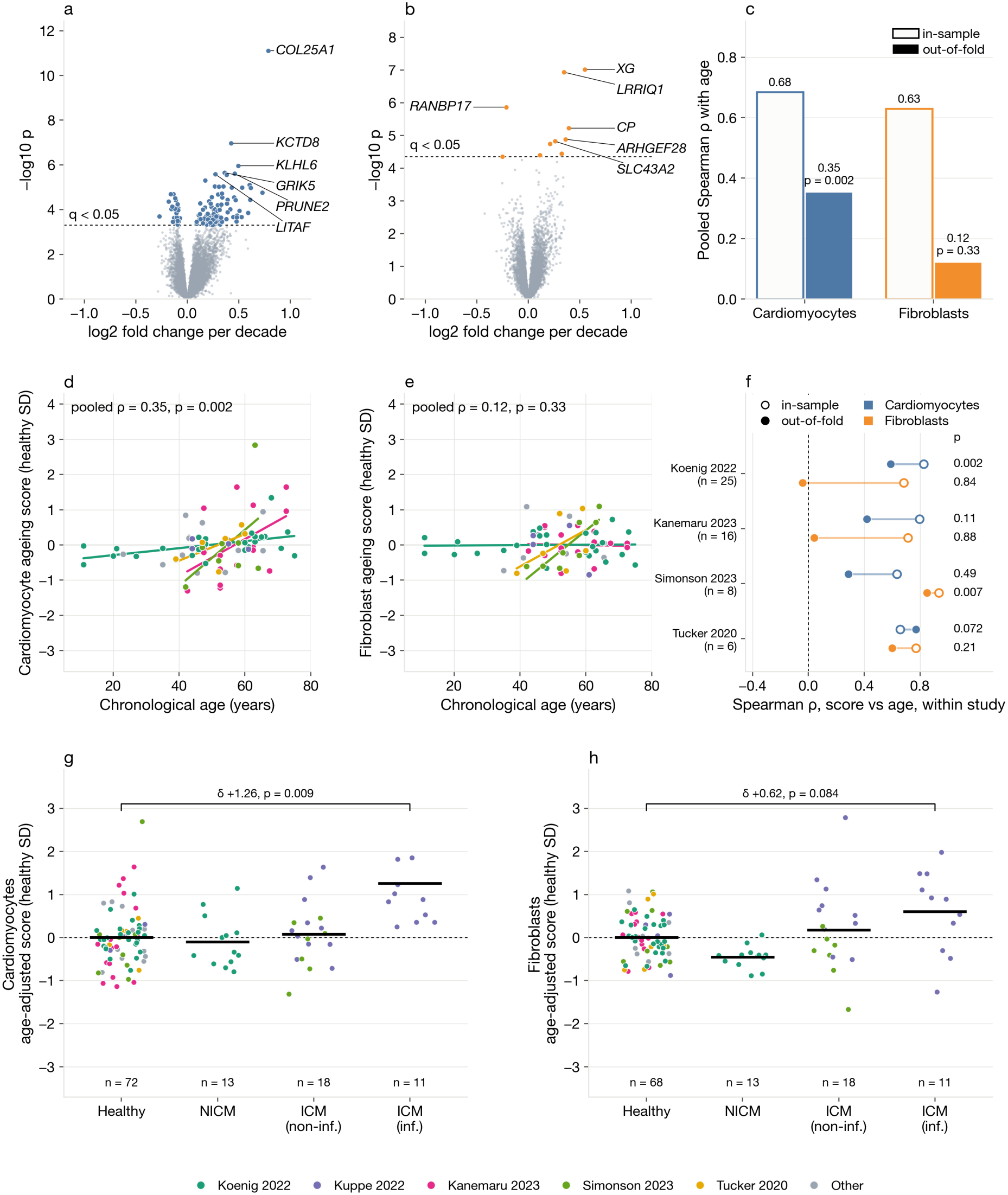
An ageing signature in cardiomyocytes and fibroblasts and the ageing score in disease. Donor-level pseudobulk of single-nucleus ventricular data; age modelled in healthy donors with PyDESeq2, adjusted for study and sex. (a, b) Age effect per gene in cardiomyocytes (a; 72 healthy donors, nine studies) and fibroblasts (b; 68 donors, eight studies); coloured genes have q < 0.05 and form the signature. (c) Pooled Spearman correlation of the donor score with age when donors are scored with a signature their own study helped to select (in-sample, open) and with a signature selected without their study (out-of-fold, filled). (d, e) Out-of-fold score against chronological age in healthy donors for cardiomyocytes (d) and fibroblasts (e), in healthy SD; lines are least-squares fits within studies with at least five healthy donors. (f) Within-study Spearman correlation of score and age for each held-out study, in-sample (open) and out-of-fold (filled), with the out-of-fold p value. (g, h) Age-adjusted score per donor profile by diagnosis in cardiomyocytes (g) and fibroblasts (h): the out-of-fold score minus the value expected for a healthy donor of the same age and study; bars are group means and points are coloured by study. Only studies with their own healthy donors contribute; HCM and AS have none and are not shown. Brackets show the difference δ between ICM (infarcted regions) and healthy donors of the same age and study and its p, from a linear regression of the score on disease status, age and study.

#### The ageing signature tracks age in sample and out of fold in cardiomyocytes

Both signatures track age closely (pooled Spearman ρ = 0.68 in cardiomyocytes and 0.63 in fibroblasts; Figure 4c) when scored on the healthy donors used to create the ageing score. Utilising out-of-fold validation, the cardiomyocyte score kept a significant association with age (ρ = 0.35, p = 0.002; +0.18 healthy SD per decade within study, p = 0.007; Figure 4d), whereas the fibroblast association pointed in the same direction but did not reach statistical significance (ρ = 0.12, p = 0.33; +0.04 healthy SD per decade, p = 0.41; Figure 4e).

For all applicable studies (Figure 4f), the cardiomyocyte signature predicted age in the largest held-out cohort, Koenig et al.^5^ (n = 25, ρ = 0.59, p = 0.002), and was positive in every other study large enough to test (Kanemaru et al.^2^, ρ = 0.42; Simonson et al.^36^, ρ = 0.29; Tucker et al.^37^, ρ = 0.77). In fibroblasts, the out-of-fold correlation was close to zero in the two largest cohorts (Koenig et al.^5^, ρ = −0.04; Kanemaru et al.^2^, ρ = 0.04), and clearly positive correlations were confined to Simonson et al.^36^ (n = 8, ρ = 0.85) and Tucker et al.^37^ (n = 6, ρ = 0.60). We therefore regard the cardiomyocyte signature as a reproducible marker of chronological age, while the fibroblast signature showed a weaker association that did not reach significance out of fold and needs larger cohorts to be confirmed.

#### The effect of disease on cardiomyocytes and fibroblasts along the ageing axis depends on disease state

We next assessed whether diseased hearts score older or younger than healthy hearts of the same age (Figure 4g, h). As age differs between diagnostic groups, chronological age was included as a covariate in every model. Also, only studies in which both healthy and diseased donors were available contributed. In cardiomyocytes, neither NICM (Koenig et al.^5^, 13 vs 25 donors; δ = −0.12 healthy SD, 95% CI −0.56 to 0.33, p = 0.60) nor non-infarcted regions of ICM hearts (Kuppe et al.^6^ and Simonson et al.^36^, 18 vs 12 donors; δ = −0.03, 95% CI −0.56 to 0.51, p = 0.93) differed from healthy donors. However, infarcted regions scored older (Kuppe et al.^6^, 11 vs 4 donors; δ = +1.26, 95% CI 0.32 to 2.20, p = 0.009; Figure 4g).

In fibroblasts, NICM donors scored lower than healthy donors (δ = −0.45, 95% CI −0.78 to −0.12, p = 0.008; Figure 4h). Non-infarcted regions of ICM hearts did not differ from healthy donors (δ = −0.02, 95% CI −0.50 to 0.46, p = 0.95), while infarcted regions scored higher without reaching significance (δ = +0.62, 95% CI −0.08 to 1.32, p = 0.084). As the fibroblast signature did not track age significantly out of fold, these differences cannot be read as shifts along a validated ageing axis; they are exploratory and require follow-up studies with larger numbers of donors.

#### Infarcted myocardium shifts cardiomyocytes towards increased ageing

We analysed whether the infarct itself, rather than ischaemic disease in general, moves cells along the ageing axis. In cardiomyocytes, infarcted regions scored 1.08 healthy SD higher than non-infarcted regions of the same age and study (95% CI 0.21 to 1.96, p = 0.016; Figure 4g), while cardiomyocytes of non-infarcted regions did not differ from healthy ones (δ = −0.03). Of the three donors sampled in both regions, two (P2 and P9) scored higher in the infarcted than in the non-infarcted region. For fibroblasts, the results point the same way but did not reach significance (infarcted versus non-infarcted Δ = +0.26, 95% CI −0.53 to 1.04, p = 0.52; infarcted versus healthy δ = +0.62, p = 0.084).

Together, these results show a reproducible ageing signature in cardiomyocytes that chronic cardiomyopathy does not engage, whereas infarcted myocardium shifts cardiomyocytes towards older-looking expression profiles relative to both healthy tissue and non-infarcted regions.

## Discussion

Herein, we assembled an integrated single-cell and single-nucleus transcriptome atlas of the human heart, benchmarking and optimising the parameter set of the best-performing integration method scANVI. The derived atlas of scRNA-seq and snRNA-seq data, CARTA, comprises 2,310,777 cells and nuclei from 182 donors. Every study was re-processed from its count matrix under a uniform, principled pipeline. On this basis, we showcase the utility of the resulting platform by asking two main questions: first, we assessed transcriptomic changes in different cardiac pathologies, with a specific focus on conserved signatures across settings; second, we investigated how gene programmes of cardiomyocytes change in disease, and whether cardiac cell types carry a reproducible transcriptional trace of age.

### A harmonised resource for cross-study analyses

Single-study atlases have defined the cell types of the healthy heart^1,2^ and the cellular changes in dilated, hypertrophic and ischaemic cardiomyopathy^5,6,33,38^, but each was processed with its own gene annotation, filters and labels. Datar et al.^10^ removed these differences for nine single-nucleus studies by re-processing them against one reference transcriptome, where possible, from the sequencing reads^10^. CARTA combines 18 studies, including multiple smaller, yet often high-quality studies (for example, large-scale efforts which contributed only a small number of heart samples when profiling many diverse organs, such as Tabula Sapiens^39^) which contribute to data heterogeneity but should also improve reliability and robustness of the resulting resource. This was achieved by building from the released count matrices (thus not dependent on access to raw sequencing reads) and implementing a custom method to precisely reconcile gene identifiers to the same release, which is provided as a software package as part of this publication.

Integration quality depends on model and parameter choices^18^. First, we chose scANVI, which has been proved to perform best in previous studies^18^. Additionally, whilst others settled their integration settings on a subset of the data or with a more restricted parameter search^10^, or used only a subset of genes for integration^10^, we embarked on a large-scale computational effort training a range of scANVI architecture configurations on the full atlas, using all 26,817 genes instead of a highly variable gene selection, and chose the final model in an unbiased way according to objective benchmarks. This optimisation step showed once more that hyperparameter choice is indeed important, with network width and depth influencing performance more than latent size.

Our subsequent ensemble cell-type annotation agreed with author labels for 97.7% of cells where these were available, and it labelled a further 23.5% of cells that had no usable author label. Together with the harmonised donor metadata, which also holds clinical variables beyond those analysed here (Supplementary Figure 1), this enabled the following large-scale analyses.

### A core disease signature shared by ischaemic and non-ischaemic cardiomyopathy

In a first step, we assessed transcriptional changes in cardiac disease. Alongside disease-specific changes in gene expression, we found conserved signatures that held across heterogeneous cardiac pathologies (non-ischaemic and ischaemic aetiologies) and cell types.

Using donor pseudobulk, we found differentially expressed genes in all three diagnoses and in each of the five major cell types (107 to 3,472 genes per cell type and diagnosis). The core disease signature includes genes that are differentially expressed in the same direction in all analysable disease states, and comprised 118 genes in cardiomyocytes, 109 in mural cells, 100 in fibroblasts, 40 in endothelial cells and 28 in myeloid cells.

This is in line with the convergence of transcriptional profiles between dilated and hypertrophic cardiomyopathy^33^, and with the shared as well as genotype-specific responses reported in non-ischaemic cardiomyopathies^38^. It also agrees with a cross-study analysis of bulk and single-nucleus data, in which the multicellular programmes of heart failure were hardly associated with aetiology^9^.

### Fibroblast activation and cardiomyocyte remodelling in the core signature

Within this manuscript, we focused on the fibroblast and cardiomyocyte signatures as examples. The transcriptomic changes in fibroblasts read as a programme of fibroblast activation: *FAP*, which marks activated cardiac fibroblasts and can be targeted to reduce cardiac fibrosis^40^, increased together with matrix-related genes such as *AEBP1* and *COL16A1*, whereas *SCARA5*, which marks a fibroblast population proposed as myofibroblast progenitors in the infarcted heart^6^, decreased. In the same study, *SCARA5* expression fell along the inferred trajectory from *SCARA5*-expressing fibroblasts to myofibroblasts, so the decrease we observed fits a shift of fibroblasts towards the activated state. FAP protein has likewise been detected at intermediate levels in chronic ischaemic and non-ischaemic cardiomyopathy and at high levels after acute infarction^41^, in line with the increase we observed in all three diagnoses, which was largest in infarcted regions. *AEBP1* has been identified as a regulator of cardiac fibrosis in myofibroblasts of hearts with dilated and ischaemic cardiomyopathy and among the key genes of fibroblast activation in hypertrophic cardiomyopathy^35,42^.

In cardiomyocytes, several core genes have previously been linked to heart failure, among them *BCL2* and *UCHL1*, which increased, and *FHL2*, which decreased. BCL2 protein is increased in failing human hearts with ischaemic as well as dilated cardiomyopathy, which has been interpreted as a compensatory anti-apoptotic response^43,44^. FHL2 protein is reduced in failing human left ventricles^45^, and FHL2 suppresses calcineurin and limits hypertrophic growth in experimental models^46^, so its lower expression may weaken a brake on hypertrophic signalling. UCHL1 protein is higher in failing human hearts^47^ and rises in mouse and human cardiomyocytes after myocardial infarction^48^, and *UCHL1* marks border-zone cardiomyocytes of infarcted human hearts^28^. The genes whose levels decreased in all three diagnoses include *CKM* and genes of mitochondrial metabolism such as *COX5A*, *COX5B*, *MDH2* and *IDH2*, in line with the loss of metabolic programmes described below. Three further core genes, *UNC80*, *PLCE1* and *C5AR1*, were also strongly increased in ventricular cardiomyocytes in dilated cardiomyopathy in three studies re-analysed by Datar et al.^10^; however, our data extend this to ischaemic cardiomyopathy. *C5AR1* encodes the receptor for the complement fragment C5a and it was found that, in mice, cardiomyocytes express this receptor and increase it after ischaemia–reperfusion^49^. The largest increases were seen for *STAT4*, *NRXN3* and *FLRT2*. *STAT4* expression was previously found to be higher in myocardial tissue of patients with heart failure of various aetiologies^50^, whereas in rat models of diabetic cardiomyopathy and of myocardial ischaemia–reperfusion cardiac STAT4 protein was reduced and its overexpression lowered apoptosis in H9C2 cardiomyoblasts^51,52^. *NRXN3* is known in the human heart as a marker of neural cells^1,2^ and of activated fibroblasts in hypertrophic cardiomyopathy^42^, and *FLRT2* is required in the epicardium for heart morphogenesis in mice^53^. Neither has, to our knowledge, received much attention in cardiomyocytes of the human diseased heart. These genes, like others of the remaining core genes, are candidates for further investigation. In both cell types the changes were largest in infarcted regions, consistent with the more extensive remodelling there.

### Cardiomyocytes lose contractile programmes in chronic cardiomyopathy and metabolic programmes in NICM

We described cardiomyocytes by gene programmes and tested them per donor. Lower transcript levels of SERCA2a^29–31^, phospholamban^29,31^, the ryanodine receptor^29,32^ and α-myosin heavy chain^27^ are well characterised from bulk tissue of failing human ventricles. We found the same in cardiomyocyte nuclei: a programme built around these genes was lower in NICM and in non-infarcted regions of ICM hearts. Moreover, lower expression of oxidative-phosphorylation and fatty-acid-metabolism genes in cardiomyocytes is also well described^9^ and we were able to replicate this in our study, where the expression of such programmes was reduced in NICM.

Infarcted myocardium differed in a further respect: TGF-β signalling was higher than in healthy donors, and cardiomyocytes expressing stress markers^2,6^ were far more frequent (a mean of 46% of cardiomyocyte nuclei, against 11% in healthy donors).

### Cardiomyocytes carry a reproducible ageing signature

Previous work has assessed the transcriptomic effects of ageing^5^, mostly on individual cell types and within single cohorts; however, a robust ageing signature that validates in held-out cohorts has not yet been reported. Using healthy donors from nine studies, we found 111 age-associated genes in cardiomyocytes. Using a leave-one-study-out gene selection process, the score tracked age out of fold (ρ = 0.35, p = 0.002) and reached significance on its own in the largest held-out cohort. Within studies, the slope of the score on age was +0.18 healthy SD per decade (p = 0.007), where one healthy SD is the within-study standard deviation of the score among healthy donors.

Most of the leading age-associated genes have not, to our knowledge, been linked to cardiac ageing in humans. *COL25A1*, the gene most strongly associated with age in cardiomyocytes in our analysis, encodes collagen XXV, a transmembrane collagen first identified in the amyloid plaques of Alzheimer’s disease and required for the innervation of skeletal muscle by motor neurons^54^. Two further genes have established roles in the heart: a variant near *LITAF* is associated with the QT interval^55,56^, and LITAF lowers the abundance of L-type calcium channels in cardiomyocytes^57^, while *PDLIM3* encodes the α-actinin-associated LIM protein, whose loss leads to right-ventricular dilation and dysfunction in mice^58^. For *KCTD8*, *KLHL6*, *GRIK5* and *PRUNE2* we found no earlier report in cardiac ageing. In fibroblasts, the lower expression of *RANBP17* with age agrees with the age-dependent decline of this nuclear transport receptor in human fibroblasts and in neurons derived from them^59^, whereas *XG* and *LRRIQ1* have, to our knowledge, not been linked to cardiac ageing.

On the ageing axis for cardiomyocytes, only infarcted regions of ICM hearts appeared older, both compared to healthy donors (+1.26 healthy SD, p = 0.009) and compared to non-infarcted regions (+1.08 healthy SD, p = 0.016). We found no difference for NICM (−0.12 healthy SD, p = 0.60) or non-infarcted regions (−0.03 healthy SD, p = 0.93). This effect was also observable in fibroblasts, but did not reach significance (infarcted regions were +0.62 healthy SD above healthy donors, p = 0.084, and +0.26 healthy SD above non-infarcted regions, p = 0.52). The comparison within ICM is adjusted for age and study. It suggests that the infarct itself, rather than ischaemic disease in general, shifts cardiomyocytes towards an older expression profile. This fits experimental work in which cardiomyocytes acquire a senescence-like phenotype with age^60^ and senescent cells impair recovery after myocardial infarction in aged mice^61^. It raises the possibility that injury accelerates ageing-associated programmes in the surviving myocardium.

## Limitations

Several limitations apply to this work. Donor metadata came from 18 publications with their own conventions: diagnoses and anatomical location were mapped to consensus categories; two studies reported age only in age bands. As the majority of tissue in these studies derived from explanted organs, the changes may relate to advanced disease and not necessarily extrapolate to earlier disease stages. Furthermore, healthy hearts were unused organ-donor hearts, whose cause of death and intensive-care treatment were not controlled and may affect gene expression. Also, only three diagnoses had healthy controls within the same study: NICM in one study, ICM (non-infarcted regions) in two studies and ICM (infarcted regions) in one study with four healthy donors; the HCM effect rests on an indirect comparison through the NICM donors of one study and the AS effect could not be separated from study effects, so neither was interpreted.

The core disease signature is an intersection across three contrasts and therefore conservative, limited by the least powered contrast, and it has not been validated at the protein or tissue level. Also, disease groups were predominantly male, as female disease biology is under-represented in the dataset (38% of overall donors are female, 31% of non-healthy donors are female).

The age analysis was performed cross-sectionally and captures association with chronological age. As per data availability, the age range of donors was limited, and CARTA comprises mainly donors within 30 to 70 years of age.

## Conclusion

By harmonising 18 publicly available scRNA-seq and snRNA-seq studies at the level of genes, cells and donors, CARTA supports disease comparisons and provides ageing analyses with out-of-fold validation. It reveals a core disease signature shared by ischaemic and non-ischaemic cardiomyopathy, a loss of the contractile programme of cardiomyocytes in chronic cardiomyopathy and of their metabolic programmes in NICM, and a cardiomyocyte ageing signature that is engaged by infarction but not by chronic cardiomyopathy. We provide a large-scale resource that can be used to investigate a range of biomedical questions relating to human heart disease and ageing.

## Resource availability

### Lead contact

Requests for further information and resources should be directed to the lead contact, Ajay M. Shah.

### Materials availability

This study did not generate new unique reagents.

### Data and code availability

No new sequencing data were generated for this study. All single-cell and single-nucleus RNA-sequencing datasets analysed are publicly available from the original studies (Supplementary Table 1) under the following accession numbers: Gene Expression Omnibus (GEO), GSE183852 (Koenig et al.^5^), GSE109816 and GSE121893 (Wang et al.^62^), GSE145154 (Rao et al.^35^), GSE181764 (Codden et al.^63^), GSE161921 (Larson et al.^64^), GSE224995 (Selewa et al.^65^), GSE156703 (Sim et al.^66^), GSE134355 (Han et al.^67^), GSE165839 (Hocker et al.^68^), GSE159929 (He et al.^69^), GSE201333 (Tabula Sapiens Consortium^39^) and GSE138262 (Wehrens et al.^34^); Broad Institute Single Cell Portal, SCP1303 (Chaffin et al.^33^), SCP1849 (Simonson et al.^36^), SCP498 (Tucker et al.^37^) and SCP1479 (Eraslan et al.^70^); ArrayExpress, E-MTAB-12916 (Kanemaru et al.^2^; processed data at https://www.heartcellatlas.org) and E-MTAB-11268 (Nicin et al.^71^); CELLxGENE, https://cellxgene.cziscience.com/collections/8191c283-0816-424b-9b61-c3e1d6258a77 (Kuppe et al.^6^). CARTA, comprising raw counts, harmonised donor and sample metadata, consensus cell-type labels and the scANVI latent representation as well as the scANVI model, will be shared by the lead contact upon reasonable request. The contributing studies, per-study quality-control counts, the integration benchmark, the core disease signatures, the cardiomyocyte gene programmes with their sources and effects, and the age-associated genes are provided in Supplementary Tables 1–7.

All code used to convert and harmonise the datasets, to perform quality control, integration, benchmarking and cell-type annotation, to run the differential expression, cardiomyocyte gene-programme and age analyses, and to generate the figures is available on GitHub at https://github.com/robisc/cardiac-transcriptome-atlas. The method used to reconcile gene identifiers across Ensembl releases is also provided as a standalone Python package with a command-line tool, gene-release-align (https://pypi.org/project/gene-release-align/). Model training and benchmarking were done in Python 3.12 with scvi-tools 1.3.0, scib-metrics 0.5.4, scanpy 1.11.1 and anndata 0.11.4; the package versions used for the donor-level analyses are given in the Methods.

Any additional information required to reanalyse the data reported in this paper is available from the lead contact upon request.

## Acknowledgements

We thank all donors and their families, whose generosity made the original studies and thereby this work possible. We also thank the authors of the analysed studies for making their data publicly available. The analyses were run on the King’s Computational Research, Engineering and Technology Environment (CREATE) at King’s College London (https://doi.org/10.18742/rnvf-m076).

This study was supported by King’s British Heart Foundation Centre of Research Excellence (RE/18/2/34213, RE/24/130035). R.J.E.A.S. was supported by the British Heart Foundation (RE/24/130035). R.R.O. was supported by the British Heart Foundation (RE/18/2/34213). C.K.T.J. was supported by the British Heart Foundation (RE/24/130035). A.Z. was supported by the British Heart Foundation (PG/24/11770). K.T. was supported by Diabetes UK (24/0006757). A.M.S. was supported by the British Heart Foundation (RG/20/3/34823, CH/1999001/11735) and the Medical Research Council (MR/Z504658/1).

## Declaration of generative AI and AI-assisted technologies in the manuscript preparation process

During the preparation of this work, the authors used Claude (Anthropic, Fable 5.2) to generate and review code for the analyses and figures and to draft and revise the manuscript text. After using this tool, the authors reviewed and edited the content and take full responsibility for the content of the published article.

## Author contributions

R.R.O., R.J.E.A.S., K.T. and A.M.S. conceptualised the study and designed the experiments. R.R.O. and R.J.E.A.S. conducted the experiments and analyses. R.R.O., R.J.E.A.S., K.T. and A.M.S. wrote and revised the manuscript. C.K.T.J. and A.Z. contributed to the study design and the interpretation of the results. All authors critically revised the manuscript and approved the final version.

## Supplementary information

Supplementary Figures 1 and 2 and Supplementary Tables 1, 2, 3 and 5 are shown below. All seven tables are provided in full as one Excel workbook.

**Supplementary Figure 1:**
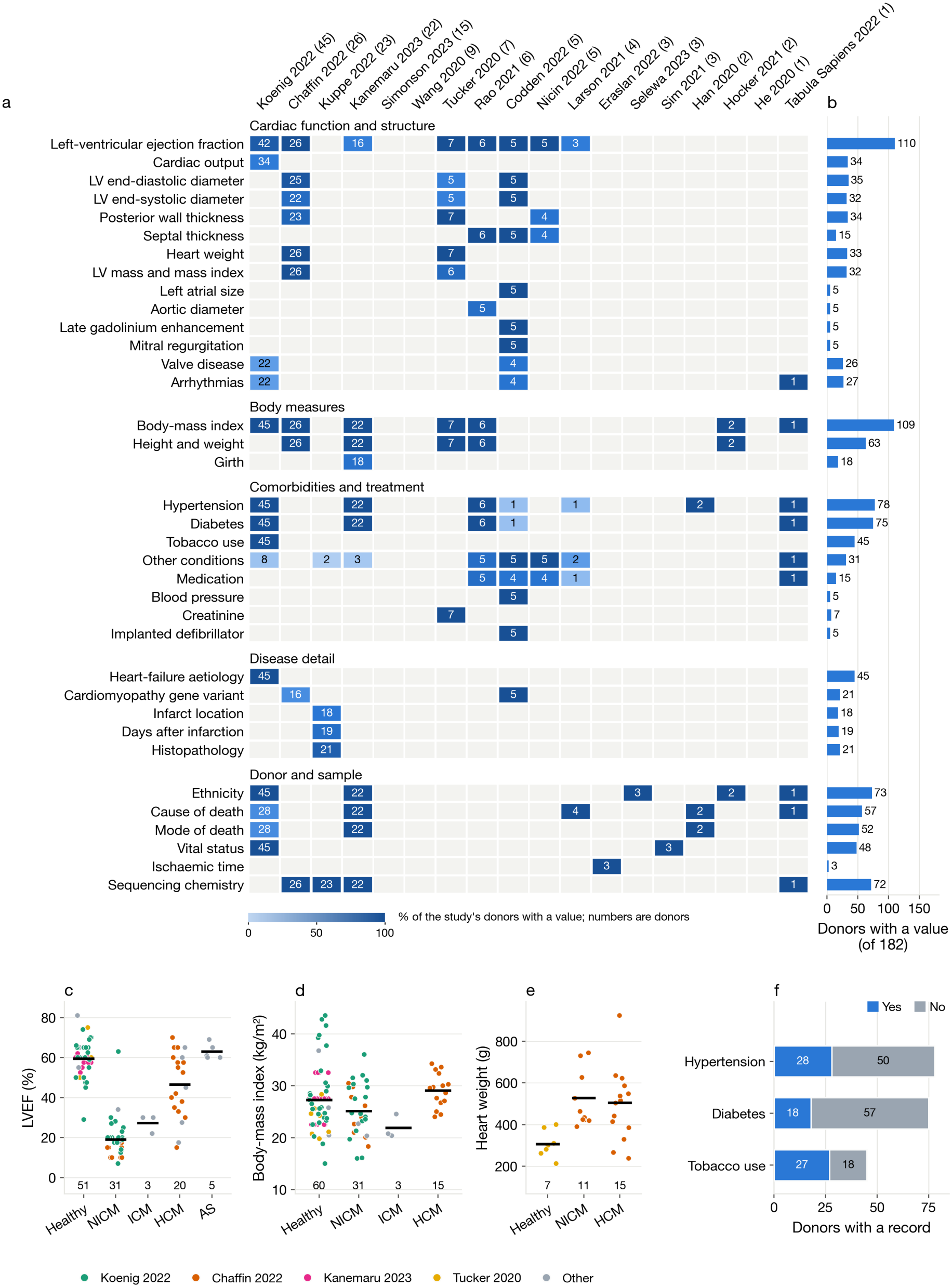
Donor metadata beyond the analysed variables. (a) Donors with a value for each clinical variable, per study; studies are cited with their number of donors in brackets. Tile colour gives the share of the study’s donors with a value. (b) Donors with a value per variable, of 182. (c–e) LVEF (c), body-mass index (d) and heart weight (e) per donor by diagnosis; points are coloured by study, bars are group means, numbers give donors, and the two ICM regions form one group. (f) Donors with and without hypertension, diabetes and tobacco use among those with a record. Values are shown as reported by the original studies.

**Supplementary Figure 2:**
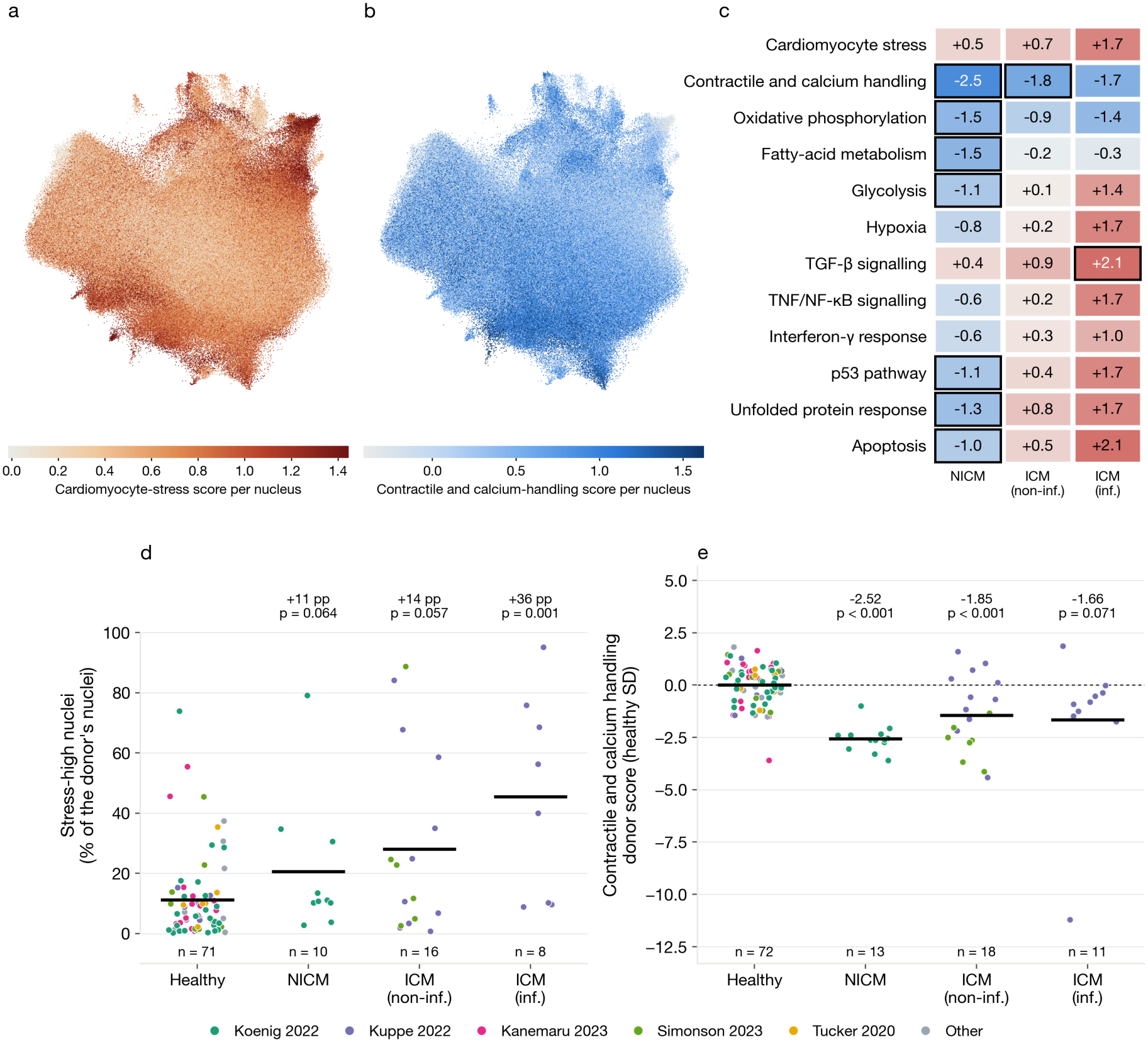
Cardiomyocyte gene programmes in disease. (a, b) UMAP of the scANVI latent space for the 463,626 ventricular cardiomyocyte nuclei, coloured by the per-nucleus score of the cardiomyocyte-stress programme (a) and of the adult contractile and calcium-handling programme (b); colour scales span the 2nd to 98th percentile. (c) Difference δ between each diagnosis and healthy donors of the same age and study for each of the 12 programmes, on donor-level scores in healthy SD. Bold frames: q < 0.05. (d) Share of stress-high nuclei per donor profile with at least 200 cardiomyocyte nuclei (nuclei above the 90th percentile of the healthy nuclei of the same study); numbers give the difference from healthy donors of the same study in percentage points. (e) Donor score of the contractile and calcium-handling programme with δ and its p. In d and e, bars are group means, points are donor profiles coloured by study, and only studies with their own healthy donors are shown.

**Supplementary Table 1:** Studies in the integrated atlas and donor composition by sex and disease state. The 18 studies that passed quality control are listed, comprising 182 donors in total. Six donors (P2, P3 and P9 of Kuppe et al.; ICM-1, ICM-2 and ICM-3 of Rao et al.) contributed both an infarcted and a non-infarcted sample, so the disease-state columns sum to 188. Studies are referred to by first author throughout the text. F, female; M, male; AS, aortic stenosis; HCM, hypertrophic cardiomyopathy; ICM inf. and ICM non-inf., infarcted and non-infarcted regions of ischaemic cardiomyopathy; NICM, non-ischaemic cardiomyopathy.

| Study | Donors | sex |  | disease state |  |  |  |  |  |
|  |  | F | M | AS | HCM | ICM inf. | ICM non-inf. | NICM | Healthy |
|---|---|---|---|---|---|---|---|---|---|
| Koenig et al.<sup>**5**</sup>, Nat Cardiovasc Res, 2022 | 45 | 21 | 24 | 0 | 0 | 0 | 0 | 18 | 27 |
| Chaffin et al.<sup>**33**</sup>, Nature, 2022 | 26 | 9 | 17 | 0 | 15 | 0 | 0 | 11 | 0 |
| Kuppe et al.<sup>**6**</sup>, Nature, 2022 | 23 | 5 | 18 | 0 | 0 | 11 | 11 | 0 | 4 |
| Kanemaru et al.<sup>**2**</sup>, Nature, 2023 | 22 | 11 | 11 | 0 | 0 | 0 | 0 | 0 | 22 |
| Simonson et al.<sup>**36**</sup>, Cell Rep, 2023 | 15 | 8 | 7 | 0 | 0 | 0 | 7 | 0 | 8 |
| Wang et al.<sup>**62**</sup>, Nat Cell Biol, 2020 | 9 | 1 | 8 | 0 | 0 | 0 | 0 | 4 | 5 |
| Tucker et al.<sup>**37**</sup>, Circulation, 2020 | 7 | 4 | 3 | 0 | 0 | 0 | 0 | 0 | 7 |
| Rao et al.<sup>**35**</sup>, Basic Res Cardiol, 2021 | 6 | 0 | 6 | 0 | 0 | 3 | 3 | 2 | 1 |
| Codden et al.<sup>**63**</sup>, Cardiol Cardiovasc Med, 2022 | 5 | 3 | 2 | 0 | 5 | 0 | 0 | 0 | 0 |
| Nicin et al.<sup>**71**</sup>, Nat Cardiovasc Res, 2022 | 5 | 1 | 4 | 5 | 0 | 0 | 0 | 0 | 0 |
| Larson & Chin<sup>**64**</sup>, BMC Med Genomics, 2021 | 4 | 2 | 2 | 0 | 0 | 0 | 0 | 0 | 4 |
| Eraslan et al.<sup>**70**</sup>, Science, 2022 | 3 | 2 | 1 | 0 | 0 | 0 | 0 | 0 | 3 |
| Selewa et al.<sup>**65**</sup>, Nat Commun, 2023 | 3 | 0 | 3 | 0 | 0 | 0 | 0 | 0 | 3 |
| Sim et al.<sup>**66**</sup>, Circulation, 2021 | 3 | 1 | 2 | 0 | 0 | 0 | 0 | 0 | 3 |
| Han et al.<sup>**67**</sup>, Nature, 2020 | 2 | 1 | 1 | 0 | 0 | 0 | 0 | 0 | 2 |
| Hocker et al.<sup>**68**</sup>, Sci Adv, 2021 | 2 | 1 | 1 | 0 | 0 | 0 | 0 | 0 | 2 |
| He et al.<sup>**69**</sup>, Genome Biol, 2020 | 1 | 0 | 1 | 0 | 0 | 0 | 0 | 0 | 1 |
| Tabula Sapiens Consortium<sup>**39**</sup>, Science, 2022 | 1 | 0 | 1 | 0 | 0 | 0 | 0 | 0 | 1 |

**Supplementary Table 2:** Cells and nuclei per study at each processing stage. Number of cells and nuclei of each of the 19 collected studies after conversion to a common gene axis, after quality control (total counts of at least 200; mitochondrial and ribosomal fractions below 20% for whole cells and 5% for nuclei; samples with fewer than 30 cells dropped) and after removal of doublets (Scrublet score of 0.3 or higher). Retained at quality control is the share of converted cells and nuclei that passed quality control.

| **Study** | **After conversion** | **After quality control** | **After doublet removal** | **Retained at quality control** | **Removed as doublets** |
|---|---|---|---|---|---|
| Chaffin et al., Nature, 2022 | 592,689 | 405,995 | 404,282 | 68.5% | 1,713 |
| Codden et al., Cardiol Cardiovasc Med, 2022 | 262,170 | 9,193 | 9,192 | 3.5% | 1 |
| Eraslan et al., Science, 2022 | 36,574 | 36,574 | 36,144 | 100.0% | 430 |
| Han et al., Nature, 2020 | 20,000 | 13,934 | 13,856 | 69.7% | 78 |
| He et al., Genome Biol, 2020 | 7,881 | 7,336 | 7,222 | 93.1% | 114 |
| Hocker et al., Sci Adv, 2021 | 35,936 | 35,792 | 35,688 | 99.6% | 104 |
| Kanemaru et al., Nature, 2023 | 704,296 | 672,926 | 671,060 | 95.5% | 1,866 |
| Koenig et al., Nat Cardiovasc Res, 2022 | 270,475 | 266,265 | 265,255 | 98.4% | 1,010 |
| Kuppe et al., Nature, 2022 | 357,999 | 337,364 | 326,336 | 94.2% | 11,028 |
| Larson & Chin, BMC Med Genomics, 2021 | 236,327 | 8,445 | 8,423 | 3.6% | 22 |
| Nicin et al., Nat Cardiovasc Res, 2022 | 30,079 | 27,427 | 27,158 | 91.2% | 269 |
| Rao et al., Basic Res Cardiol, 2021 | 110,720 | 64,387 | 63,730 | 58.2% | 657 |
| Selewa et al., Nat Commun, 2023 | 49,359 | 47,781 | 47,420 | 96.8% | 361 |
| Sim et al., Circulation, 2021 | 9,416 | 9,235 | 9,087 | 98.1% | 148 |
| Simonson et al., Cell Rep, 2023 | 99,684 | 99,659 | 98,536 | 100.0% | 1,123 |
| Tabula Sapiens Consortium, Science, 2022 | 11,505 | 8,203 | 8,086 | 71.3% | 117 |
| Tucker et al., Circulation, 2020 | 287,269 | 280,739 | 275,527 | 97.7% | 5,212 |
| Wang et al., Nat Cell Biol, 2020 | 13,487 | 3,775 | 3,775 | 28.0% | 0 |
| Wehrens et al., Cell Rep, 2022 | 6,144 | 0 | 0 | 0.0% | 0 |

**Supplementary Table 3:**
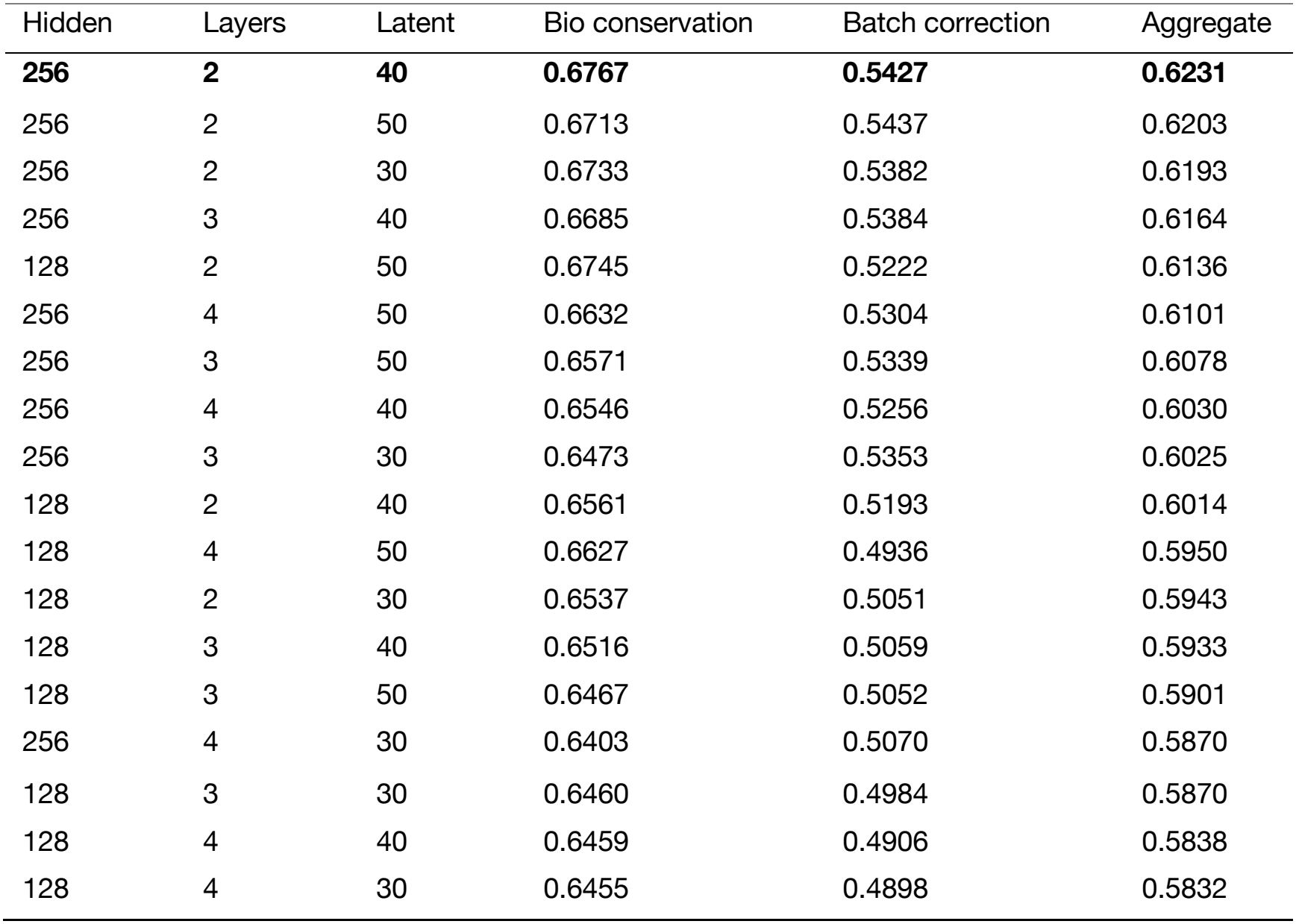
Hyperparameters for the scANVI models and their benchmarking results, ordered by aggregate score. Bio conservation is the mean of isolated labels, k-means normalised mutual information (NMI), k-means adjusted Rand index (ARI), label silhouette and cell-type local inverse Simpson’s index (cLISI); batch correction is the mean of batch silhouette, integration local inverse Simpson’s index (iLISI), graph connectivity and principal component regression (PCR) comparison. The selected model is highlighted in bold.

**Supplementary Table 4:** Core disease signature per cell type. Genes changed in the same direction in NICM, ICM (non-infarcted regions) and ICM (infarcted regions) against healthy donors (donor pseudobulk, one PyDESeq2 model per cell type with study, sex and diagnosis as covariates, q < 0.05 and absolute log2 fold change > 0.5 in each of the three diagnoses). Log2 fold changes are disease against healthy. This table is provided in the Excel workbook.

**Supplementary Table 5:** Cardiomyocyte gene programmes and their sources. The 12 gene programmes used to describe cardiomyocytes, defined before scoring. For the two programmes taken from the cardiac literature every gene is listed with the publications that name it; the ten pathways are MSigDB Hallmark gene sets as provided by the decoupler package^72^. The source of every single gene is listed in the Excel workbook.

| **Programme** | **Genes or gene set** | **Source** |
|---|---|---|
| Cardiomyocyte stress (natriuretic / border-zone) | *NPPA, NPPB, MYH7, ACTA1, ANKRD1, XIRP2, LMCD1, PFKP, DES, UCHL1, FOXP1* | Lowes et al., J Clin Invest, 1997; van Duijvenboden et al., Circulation, 2019; Koenig et al., Nat Cardiovasc Res, 2022; Kuppe et al., Nature, 2022; Kanemaru et al., Nature, 2023 |
| Adult contractile and calcium handling | *ATP2A2, PLN, RYR2, MYH6, CKM* | Mercadier et al., J Clin Invest, 1990; Arai et al., Circ Res, 1993; Go et al., J Clin Invest, 1995; Linck et al., Cardiovasc Res, 1996; Lowes et al., J Clin Invest, 1997; Koenig et al., Nat Cardiovasc Res, 2022 |
| Oxidative phosphorylation | MSigDB HALLMARK_OXIDATIVE_PHOSPHORYLATION (200 genes) | Liberzon et al., Cell Syst, 2015 |
| Fatty-acid metabolism | MSigDB HALLMARK_FATTY_ACID_METABOLISM (157 genes) | Liberzon et al., Cell Syst, 2015 |
| Glycolysis | MSigDB HALLMARK_GLYCOLYSIS (200 genes) | Liberzon et al., Cell Syst, 2015 |
| Hypoxia | MSigDB HALLMARK_HYPOXIA (200 genes) | Liberzon et al., Cell Syst, 2015 |
| TGF-β signalling | MSigDB HALLMARK_TGF_BETA_SIGNALING (54 genes) | Liberzon et al., Cell Syst, 2015 |
| TNF/NF-κB signalling | MSigDB HALLMARK_TNFA_SIGNALING_VIA_NFKB (200 genes) | Liberzon et al., Cell Syst, 2015 |
| Interferon-γ response | MSigDB HALLMARK_INTERFERON_GAMMA_RESPONSE (200 genes) | Liberzon et al., Cell Syst, 2015 |
| p53 pathway | MSigDB HALLMARK_P53_PATHWAY (199 genes) | Liberzon et al., Cell Syst, 2015 |
| Unfolded protein response | MSigDB HALLMARK_UNFOLDED_PROTEIN_RESPONSE (113 genes) | Liberzon et al., Cell Syst, 2015 |
| Apoptosis | MSigDB HALLMARK_APOPTOSIS (161 genes) | Liberzon et al., Cell Syst, 2015 |

**Supplementary Table 6:** Effects of disease on the cardiomyocyte gene programmes. Difference δ in the donor-level programme score between each diagnosis and healthy donors of the same age and study (linear regression on disease status, age and study; scores in healthy SD). q: p value adjusted with the Benjamini–Hochberg procedure across the 12 programmes and three diagnoses. This table is provided in the Excel workbook.

**Supplementary Table 7:** Age-associated genes in cardiomyocytes and fibroblasts. Genes associated with donor age in healthy donors at q < 0.05 (donor pseudobulk, PyDESeq2 with study, sex and age as covariates; cardiomyocytes: 72 donors from nine studies; fibroblasts: 68 donors from eight studies). Log2 fold changes and standard errors are per decade of age. This table is provided in the Excel workbook.

## References

1. Litviňuková, M. et al. Cells of the adult human heart. Nature 588, 466–472 (2020).

2. Kanemaru, K. et al. Spatially resolved multiomics of human cardiac niches. Nature 619, 801–810 (2023).

3. Farah, E. N. et al. Spatially organized cellular communities form the developing human heart. Nature 627, 854–864 (2024).

4. De Bono, C. et al. Multi-modal refinement of the human heart atlas during the first gestational trimester. Development 152, dev204555 (2025).

5. Koenig, A. L. et al. Single-cell transcriptomics reveals cell-type-specific diversification in human heart failure. *Nat*. Cardiovasc. Res. 1, 263–280 (2022).

6. Kuppe, C. et al. Spatial multi-omic map of human myocardial infarction. Nature 608, 766–777 (2022).

7. Miranda, A. M. A. et al. Single-cell transcriptomics for the assessment of cardiac disease. Nat. Rev. Cardiol. 20, 289–308 (2023).

8. North, B. J. & Sinclair, D. A. The Intersection Between Aging and Cardiovascular Disease. Circ. Res. 110, 1097–1108 (2012).

9. Lanzer, J. D. et al. A cross-study transcriptional patient map of heart failure defines conserved multicellular coordination in cardiac remodeling. Nat. Commun. 16, 9659 (2025).

10. Datar, Y., Chaffin, M., Simonson, B., Mandia, A. & Ellinor, P. T. An integrated cell atlas of 2.4 million cardiac cells across 209 individuals in health and disease. *Nat*. Cardiovasc. Res. 5, 624–637 (2026).

11. Xu, C. et al. Probabilistic harmonization and annotation of single-cell transcriptomics data with deep generative models. Mol. Syst. Biol. 17, e9620 (2021).

12. Domínguez Conde, C., et al. Cross-tissue immune cell analysis reveals tissue-specific features in humans. Science 376, eabl5197 (2022).

13. Virshup, I., Rybakov, S., Theis, F. J., Angerer, P. & Wolf, F. A. anndata: Access and store annotated data matrices. J. Open Source Softw. 9, 4371 (2024).

14. Seal, R. L. et al. Genenames.org: the HGNC resources in 2023. Nucleic Acids Res. 51, D1003–D1009 (2023).

15. Martin, F. J. et al. Ensembl 2023. Nucleic Acids Res. 51, D933–D941 (2023).

16. Wolf, F. A., Angerer, P. & Theis, F. J. SCANPY: large-scale single-cell gene expression data analysis. Genome Biol. 19, 15 (2018).

17. Wolock, S. L., Lopez, R. & Klein, A. M. Scrublet: Computational Identification of Cell Doublets in Single-Cell Transcriptomic Data. Cell Syst. 8, 281–291.e9 (2019).

18. Luecken, M. D. et al. Benchmarking atlas-level data integration in single-cell genomics. Nat. Methods 19, 41–50 (2022).

19. Lopez, R., Regier, J., Cole, M. B., Jordan, M. I. & Yosef, N. Deep generative modeling for single-cell transcriptomics. Nat. Methods 15, 1053–1058 (2018).

20. McInnes, L., Healy, J. & Melville, J. UMAP: Uniform Manifold Approximation and Projection for Dimension Reduction. Preprint at 10.48550/ARXIV.1802.03426 (2018).

21. Squair, J. W. et al. Confronting false discoveries in single-cell differential expression. Nat. Commun. 12, 5692 (2021).

22. Nguyen, H. C. T., Baik, B., Yoon, S., Park, T. & Nam, D. Benchmarking integration of single-cell differential expression. Nat. Commun. 14, 1570 (2023).

23. Muzellec, B., Teleńczuk, M., Cabeli, V. & Andreux, M. PyDESeq2: a python package for bulk RNA-seq differential expression analysis. Bioinformatics 39, btad547 (2023).

24. Benjamini, Y. & Hochberg, Y. Controlling the False Discovery Rate: A Practical and Powerful Approach to Multiple Testing. J. R. Stat. Soc. Ser. B Stat. Methodol. 57, 289–300 (1995).

25. Traag, V. A., Waltman, L. & Van Eck, N. J. From Louvain to Leiden: guaranteeing well-connected communities. Sci. Rep. 9, 5233 (2019).

26. Liberzon, A. et al. The Molecular Signatures Database Hallmark Gene Set Collection. Cell Syst. 1, 417–425 (2015).

27. Lowes, B. D. et al. Changes in gene expression in the intact human heart. Downregulation of alpha-myosin heavy chain in hypertrophied, failing ventricular myocardium. J. Clin. Invest. 100, 2315–2324 (1997).

28. Van Duijvenboden, K. et al. Conserved *NPPB*+ Border Zone Switches From MEF2- to AP-1–Driven Gene Program. Circulation 140, 864–879 (2019).

29. Arai, M., Alpert, N. R., MacLennan, D. H., Barton, P. & Periasamy, M. Alterations in sarcoplasmic reticulum gene expression in human heart failure. A possible mechanism for alterations in systolic and diastolic properties of the failing myocardium. Circ. Res. 72, 463–469 (1993).

30. Mercadier, J. J. et al. Altered sarcoplasmic reticulum Ca2(+)-ATPase gene expression in the human ventricle during end-stage heart failure. J. Clin. Invest. 85, 305–309 (1990).

31. Linck, B. et al. Messenger RNA expression and immunological quantification of phospholamban and SR-Ca2+-ATPase in failing and nonfailing human hearts. Cardiovasc. Res. 31, 625–632 (1996).

32. Go, L. O. et al. Differential regulation of two types of intracellular calcium release channels during end-stage heart failure. J. Clin. Invest. 95, 888–894 (1995).

33. Chaffin, M. et al. Single-nucleus profiling of human dilated and hypertrophic cardiomyopathy. Nature 608, 174–180 (2022).

34. Wehrens, M. et al. Single-cell transcriptomics provides insights into hypertrophic cardiomyopathy. Cell Rep. 39, 110809 (2022).

35. Rao, M. et al. Resolving the intertwining of inflammation and fibrosis in human heart failure at single-cell level. Basic Res. Cardiol. 116, 55 (2021).

36. Simonson, B. et al. Single-nucleus RNA sequencing in ischemic cardiomyopathy reveals common transcriptional profile underlying end-stage heart failure. Cell Rep. 42, 112086 (2023).

37. Tucker, N. R. et al. Transcriptional and Cellular Diversity of the Human Heart. Circulation 142, 466–482 (2020).

38. Reichart, D. et al. Pathogenic variants damage cell composition and single cell transcription in cardiomyopathies. Science 377, eabo1984 (2022).

39. The Tabula Sapiens Consortium. The Tabula Sapiens: A multiple-organ, single-cell transcriptomic atlas of humans. Science 376, eabl4896 (2022).

40. Aghajanian, H. et al. Targeting cardiac fibrosis with engineered T cells. Nature 573, 430–433 (2019).

41. Amrute, J. M. et al. Targeting immune–fibroblast cell communication in heart failure. Nature 635, 423–433 (2024).

42. Liu, X. et al. Lineage-specific regulatory changes in hypertrophic cardiomyopathy unraveled by single-nucleus RNA-seq and spatial transcriptomics. Cell Discov. 9, 6 (2023).

43. Olivetti, G. et al. Apoptosis in the Failing Human Heart. N. Engl. J. Med. 336, 1131–1141 (1997).

44. Latif, N. et al. Upregulation of the Bcl-2 family of proteins in end stage heart failure. J. Am. Coll. Cardiol. 35, 1769–1777 (2000).

45. Bovill, E., Westaby, S., Crisp, A., Jacobs, S. & Shaw, T. Reduction of four-and-a-half LIM-protein 2 expression occurs in human left ventricular failure and leads to altered localization and reduced activity of metabolic enzymes. J. Thorac. Cardiovasc. Surg. 137, 853–861 (2009).

46. Hojayev, B., Rothermel, B. A., Gillette, T. G. & Hill, J. A. FHL2 Binds Calcineurin and Represses Pathological Cardiac Growth. Mol. Cell. Biol. 32, 4025–4034 (2012).

47. Bi, H.-L. et al. The deubiquitinase UCHL1 regulates cardiac hypertrophy by stabilizing epidermal growth factor receptor. Sci. Adv. 6, eaax4826 (2020).

48. Geng, B. et al. UCHL1 protects against ischemic heart injury via activating HIF-1α signal pathway. Redox Biol. 52, 102295 (2022).

49. Zhang, H. et al. C5aR-mediated myocardial ischemia/reperfusion injury. Biochem. Biophys. Res. Commun. 357, 446–452 (2007).

50. Jiang, Z., Guo, N. & Hong, K. A three-tiered integrative analysis of transcriptional data reveals the shared pathways related to heart failure from different aetiologies. J. Cell. Mol. Med. 24, 9085–9096 (2020).

51. He, M., Li, M. & Guo, Z. STAT4 regulates cardiomyocyte apoptosis in rat models of diabetic cardiomyopathy. Acta Histochem. 124, 151872 (2022).

52. He, M., Yu, Y., Ning, S., Han, J. & Guo, Z. Effects of STAT4 on myocardial ischemia-reperfusion injury and the underlying mechanisms. Mol. Med. Rep. 30, 197 (2024).

53. Müller, P.-S. et al. The fibronectin leucine-rich repeat transmembrane protein Flrt2 is required in the epicardium to promote heart morphogenesis. Development 138, 1297–1308 (2011).

54. Tanaka, T. et al. CLAC-P/Collagen Type XXV Is Required for the Intramuscular Innervation of Motoneurons during Neuromuscular Development. J. Neurosci. 34, 1370–1379 (2014).

55. Newton-Cheh, C. et al. Common variants at ten loci influence QT interval duration in the QTGEN Study. Nat. Genet. 41, 399–406 (2009).

56. Pfeufer, A. et al. Common variants at ten loci modulate the QT interval duration in the QTSCD Study. Nat. Genet. 41, 407–414 (2009).

57. Moshal, K. S. et al. LITAF (Lipopolysaccharide-Induced Tumor Necrosis Factor) Regulates Cardiac L-Type Calcium Channels by Modulating NEDD (Neural Precursor Cell Expressed Developmentally Downregulated Protein) 4-1 Ubiquitin Ligase. Circ. Genomic Precis. Med. 12, e002641 (2019).

58. Pashmforoush, M. et al. Adult mice deficient in actinin–associated LIM-domain protein reveal a developmental pathway for right ventricular cardiomyopathy. Nat. Med. 7, 591–597 (2001).

59. Mertens, J. et al. Directly Reprogrammed Human Neurons Retain Aging-Associated Transcriptomic Signatures and Reveal Age-Related Nucleocytoplasmic Defects. Cell Stem Cell 17, 705–718 (2015).

60. Anderson, R. et al. Length-independent telomere damage drives post-mitotic cardiomyocyte senescence. EMBO J. 38, e100492 (2019).

61. Walaszczyk, A. et al. Pharmacological clearance of senescent cells improves survival and recovery in aged mice following acute myocardial infarction. Aging Cell 18, e12945 (2019).

62. Wang, L. et al. Single-cell reconstruction of the adult human heart during heart failure and recovery reveals the cellular landscape underlying cardiac function. Nat. Cell Biol. 22, 108–119 (2020).

63. Codden, C. J., Larson, A., Awata, J., Perera, G. & Chin, M. T. Single Nucleus RNA-sequencing Reveals Altered Intercellular Communication and Dendritic Cell Activation in Nonobstructive Hypertrophic Cardiomyopathy. Cardiol. Cardiovasc. Med. 6, 398–415 (2022).

64. Larson, A. & Chin, M. T. A method for cryopreservation and single nucleus RNA-sequencing of normal adult human interventricular septum heart tissue reveals cellular diversity and function. BMC Med. Genomics 14, 161 (2021).

65. Selewa, A. et al. Single-cell genomics improves the discovery of risk variants and genes of atrial fibrillation. Nat. Commun. 14, 4999 (2023).

66. Sim, C. B. et al. Sex-Specific Control of Human Heart Maturation by the Progesterone Receptor. Circulation 143, 1614–1628 (2021).

67. Han, X. et al. Construction of a human cell landscape at single-cell level. Nature 581, 303–309 (2020).

68. Hocker, J. D. et al. Cardiac cell type–specific gene regulatory programs and disease risk association. Sci. Adv. 7, eabf1444 (2021).

69. He, S. et al. Single-cell transcriptome profiling of an adult human cell atlas of 15 major organs. Genome Biol. 21, 294 (2020).

70. Eraslan, G. et al. Single-nucleus cross-tissue molecular reference maps toward understanding disease gene function. Science 376, eabl4290 (2022).

71. Nicin, L. et al. A human cell atlas of the pressure-induced hypertrophic heart. *Nat*. Cardiovasc. Res. 1, 174–185 (2022).

72. Badia-i-Mompel, P., et al. decoupleR: ensemble of computational methods to infer biological activities from omics data. Bioinforma. Adv. 2, vbac016 (2022).

